# Discovering functional networks from GWAS-derived genetic interactions

**DOI:** 10.64898/2026.12.05.771607

**Authors:** Mehrad Hajiaghabozorgi, Wen Wang, Chad L. Myers

## Abstract

**Background:** Genetic interactions can explain phenotypic variation in complex diseases but are largely overlooked in standard analyses of genome-wide association studies (GWAS). In model organisms, similarity of genetic interaction profiles has been widely used to identify functionally related genes, providing biological context for genotype–phenotype relationships. However, this principle has not been systematically applied to GWAS data.

**Results:** We present GWAS2Func, a framework that constructs genetic interaction profile similarity networks from a single GWAS cohort, and integrates networks from multiple cohorts to enhance weak functional signals. Integration is performed using BIONIC, a semi-supervised graph attention network (GAT) that learns shared latent embeddings for SNPs while leveraging Gene Ontology (GO) annotations to propagate functional information. These embeddings enable prediction of SNP functional annotations and construction of integrated functional networks. When applied to a large Parkinson’s disease (PD) cohort, as well as three independent PD cohorts with BIONIC-based integration, the resulting networks were enriched for PD-relevant biology. The trained GAT model also demonstrated strong performance in predicting SNP functional annotations, highlighting processes such as synaptic vesicle regulation and dopaminergic neurotransmission. Both single-cohort and integrated networks revealed shared modules enriched for mitochondrial and synaptic pathways, indicating consistent functional signals across datasets.

**Conclusions:** GWAS2Func translates genetic interaction signals from GWAS into functionally informative networks, enabling discovery of trait-relevant functional modules and providing a framework for systematic SNP annotation. Because it operates on standard GWAS cohorts and integrates across studies, the approach is broadly applicable to diverse human diseases and complex traits.

## Background

Genetic interactions, where combinations of genetic variants produce phenotypic effects that cannot be explained by their independent contributions, are a fundamental component of the genetic architecture of complex traits [1,2]. Studies in model organisms demonstrated that the aggregate effects of many genetic interactions, even those with small individual effects, can explain a substantial fraction of overall heritability of phenotypes [3]. In humans, genetic interactions have also been implicated in disease risk [1], but they remain underutilized in most analyses. Beyond their contribution to heritability, genetic interactions provide valuable insight into gene function because they reveal functional relationships between genes. For example, two genes involved in parallel or compensatory pathways may exhibit a “synthetic lethal” interaction, where individual gene deletions are benign, but their combined deletion is lethal. This indicates functional redundancy or compensatory mechanisms within the genetic network. Therefore, systematic characterization of genetic interactions is essential for understanding the molecular mechanisms underlying disease.

Large-scale experimental mapping of genetic interactions has been most extensively developed in model systems. In *Saccharomyces cerevisiae*, high-throughput approaches have enabled the construction of comprehensive genetic interaction networks [4], and similar strategies have been extended to other organisms such as *E. coli* [5]. These networks have revealed fundamental properties of genetic interaction organization and their close relationship to gene function [6,7].

A powerful use of the data produced by genetic interaction studies across a variety of systems is the detection of similarity among the genetic interaction profiles of genes. Two genes that interact with highly overlapping groups of genes (i.e., exhibit high profile similarity) are likely to participate in the same or a closely related biological function [6,7]. For example, in *S. cerevisiae*, this approach produced a highly informative functional network, revealing a hierarchy of functional gene modules, highly enriched for known functions [7,8], supporting the hypothesis that genetic interaction profile similarity networks can effectively group genes into functional clusters with minimal additional information about those genes. This powerful approach to unbiased mapping of functional networks has motivated efforts to extend large-scale genetic interaction mapping efforts to more complex systems, including humans, where genomes remain less characterized than model systems like yeast. Unbiased, genome-wide functional networks across many cell types could have a major impact on our understanding of human biology and disease. The emergence of CRISPR-Cas9 [9–11] genome editing approaches has spurred several genetic interaction mapping efforts in human cells [12–25], which have confirmed the value of genetic interactions for functional characterization. While powerful, these assays remain expensive and are difficult to scale across multiple phenotypes and diverse cell types [26,27], which would be necessary to fully characterize human gene function.

A complementary approach to genetic interaction mapping through reverse genetic approaches is detection of genetic interactions through association studies in population cohorts. Advances in genotyping technologies over the past two decades have significantly increased data availability for genome-wide association studies (GWAS), including the creation of large biobanks (e.g., UK Biobank [28], All of Us [29]), which enable the exploration of single and combinatorial genetic associations for a variety of human phenotypes. However, detecting genetic interactions from GWAS data is statistically challenging due to the combinatorial explosion of possible variant pairs. For example, based on genotypes consisting of ∼1 million loci, one would need to perform on the order of a trillion tests to cover all possible pairwise combinations for association with the phenotype, which poses substantial statistical power limitations for standard approaches. To address this challenge, we previously developed BridGE (Bridging Gene sets with Epistasis), a computational approach for discovering genetic interactions between and within biological pathways by aggregating signals across sets of genes [30–32]. By focusing on pathway-level interactions, BridGE significantly reduces the number of hypothesis tests compared to traditional pairwise variant analyses, thereby gaining sufficient statistical power for robust genetic interaction discoveries. This approach has been successfully applied to uncover genetic interactions for a range of complex diseases, including breast cancer, prostate cancer, Parkinson’s disease, Alzheimer’s disease, schizophrenia, hypertension, and type II diabetes [31].

The success of BridGE in identifying disease-associated pathways from various diseases indicates that valuable functional information is indeed embedded within the genetic interaction networks derived from GWAS data. We hypothesized that, analogous to methods applied to genetic interaction maps derived from reverse genetic approaches, measuring similarity among genetic interaction profiles derived from GWAS data could enable systematic inference of gene function in human populations. If successful, such an approach could be applied to population cohorts for thousands of different phenotypes, revealing the biology of genes across many different tissue/cell contexts and bioprocesses.

To this end, we developed GWAS2Func, a novel method for constructing and analyzing genetic interaction profile similarity networks directly from human GWAS data. GWAS2Func enables the identification of functional relationships among genetic variants, supports the detection of biologically coherent modules, and facilitates prediction of SNP functional annotations. We demonstrate its application in Parkinson’s disease and present a framework for integrating networks across multiple cohorts, enabling improved functional signal detection and broad applicability to large-scale biobank data.

## Results

### Overview of the GWAS2Func framework

With the goal of translating biobank genotype and phenotype data into a better understanding of disease-relevant gene function, we developed GWAS2Func, a method for constructing genetic functional networks from population cohorts of human genotypes. The GWAS2Func framework is designed to construct phenotype-specific, genetic interaction profile similarity networks from GWAS data to evaluate functional relationships among genetic variants (Fig. 1). GWAS2Func can be run on single cohorts with a phenotype of interest or can be used to build an integrated functional network from multiple independent cohorts representing a common phenotype (Fig. 1B). For single-cohort analysis (Fig. 1A), the process begins with computing SNP-level genetic interaction networks from raw genotype data using our previously developed BridGE method. BridGE computes pairwise interaction scores, classifying them as either protective or risk-associated based on their phenotypic impact. These genetic interaction networks are then used to compute pairwise profile similarity scores between genetic variants. Raw similarity scores are subsequently normalized using a null distribution derived from networks constructed after permuting the sample phenotype labels. The resulting genetic interaction profile similarity networks are then evaluated for functional enrichment using established standards like Gene Ontology (GO) [33,34] co-annotations, employing the FLEX [35] framework for precision-recall analysis (see Methods for details).

**Figure 1:**
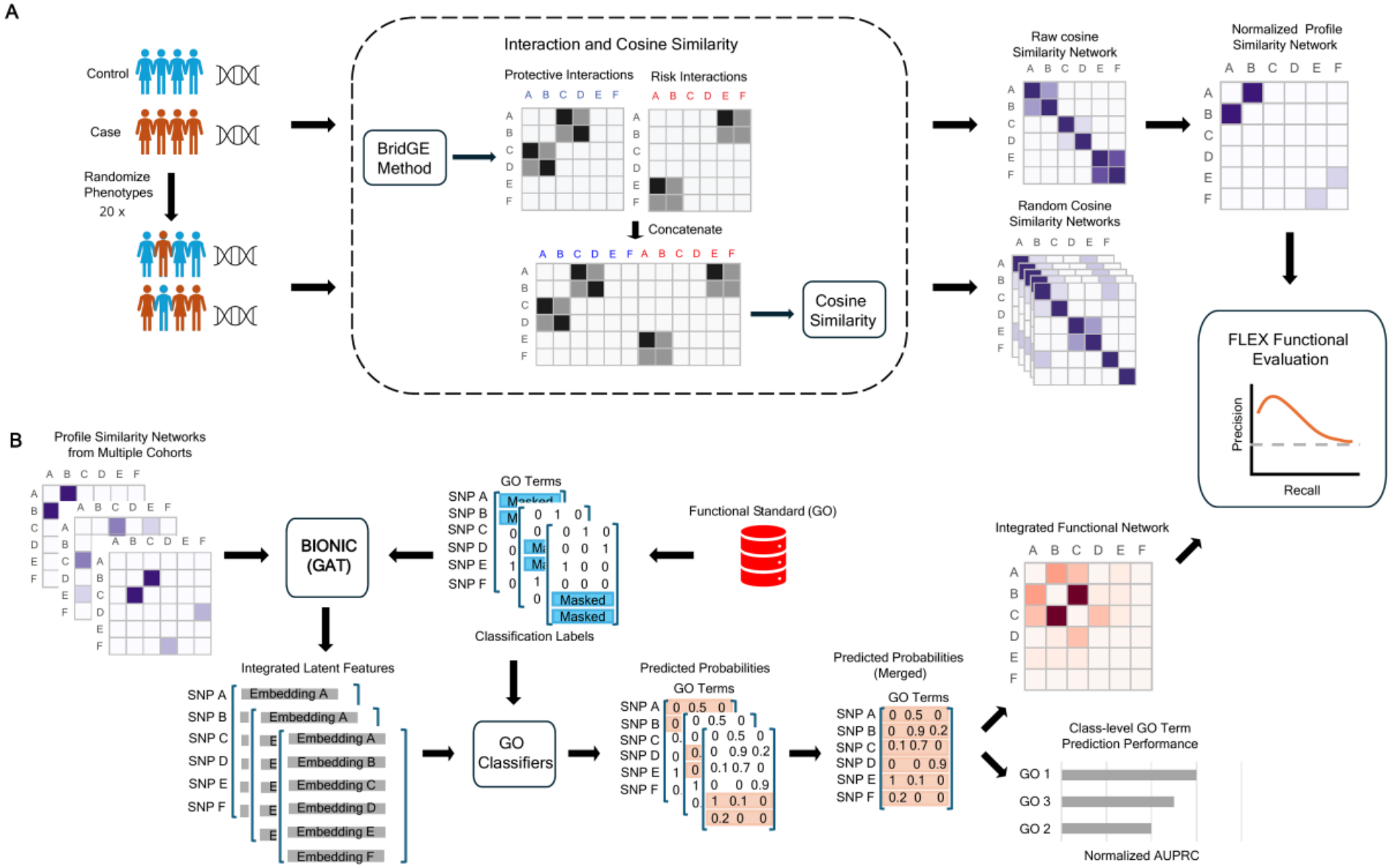
Overview of the GWAS2Func framework for constructing and integrating functional SNP networks. **A)** Generation of SNP-level functional networks from a single GWAS cohort. The BridGE method is used to compute protective and risk genetic interaction profiles from input genotype and phenotype data. A raw similarity network is then created by applying cosine similarity to the full interaction profiles (concatenated protective and risk scores). The raw similarity scores are then Z-score normalized using a null distribution generated from phenotype randomization to produce the final genetic interaction profile similarity network (i.e., functional network). This network’s functional enrichment is then evaluated using FLEX analysis against Gene Ontology (GO) standards. **B)** Integration of multiple genetic interaction profile similarity networks using BIONIC, a semi-supervised graph attention network (GAT). BIONIC takes multiple similarity networks as input and learns integrated latent embeddings for each SNP that are informed by Gene Ontology (GO) annotations. The learned embeddings are then used to train logistic regression-based GO-specific classifiers. Predicted class probabilities on held-out data are evaluated for both SNP-level GO label recovery and GO class-level prediction performance. These predicted probabilities are also used to construct an integrated functional network, the functional enrichment of which is evaluated via FLEX.

We also designed GWAS2Func to support multi-cohort analysis in which profile similarity networks are derived from multiple cohorts capturing the same or related phenotypes and then integrated to enhance functional discovery and prediction (Fig. 1B). This integration is achieved using a variant of a graph attention network (GAT) model [36], specifically BIONIC [37], which processes the input networks. BIONIC employs semi-supervised training, using a subset of known Gene Ontology (GO) labels, to transform the networks into a shared latent space where each SNP is assigned an embedding. These SNP embeddings are then used to predict SNP functional annotations. While this process is particularly powerful for multi-cohort integration, it can also be applied to a single cohort to generate SNP functional predictions. The integration process amplifies functional signals derived from shared patterns of genetic interaction across datasets, leading to improved functional enrichment and more reliable predictions. An integrated functional network is derived by computing the co-annotation joint probability for SNP pairs using the predicted probabilities from the trained GO classifiers. This network is subsequently evaluated using the FLEX framework, similar to single-cohort networks, but specifically for SNP pairs where the GO labels of both SNPs were masked for evaluation during training (see Methods).

To test the GWAS2Func method, we focused on Parkinson’s disease (PD) as the phenotype of interest. We used four distinct Parkinson’s disease (PD) cohorts obtained from dbGaP [38–40]. For each cohort, the data underwent a standard GWAS pre-processing procedure (see Methods). The IPDGC dataset (phs000918.v1.p1 [41]) served as the primary dataset for single-cohort analysis. The remaining three datasets, NINDS (phs000089.v3.p2 [42]), NGRC (phs000196.v2.p1 [43]), and CIDR (phs000126.v1.p1 [44]), all of which were generated using a common genotyping platform, were jointly pre-processed and were used for multi-cohort integration analysis. Further details on each cohort are provided in the Methods section. Supplementary figures supporting the analyses below are provided in Additional file 1 (Figs. S1-S6).

### Construction of functional networks from GWAS data

A key step in deriving functional networks from GWAS data is measuring profile similarity across SNP-level genetic interactions. The genetic interaction profiles obtained from GWAS datasets are notably sparse (Fig. 2A). This sparsity is consistent with observations from reverse genetic approaches that find interaction effects are rare because most combinations fit the expected null model [6,7,13]. The genetic interaction measurement used as part of the BridGE pipeline (mhygeSSI) assigns an interaction score of zero to any SNP pair failing to meet a nominal significance threshold (uncorrected p-value < 0.05). This high degree of sparsity motivates our use of cosine similarity to measure profile similarity. Cosine similarity is applied to concatenated protective and risk interaction profiles to measure pairwise similarity of interaction profiles between SNPs (see Methods). The similarity scores thus encode information about pairwise interaction effects that increase or decrease disease risk.

**Figure 2:**
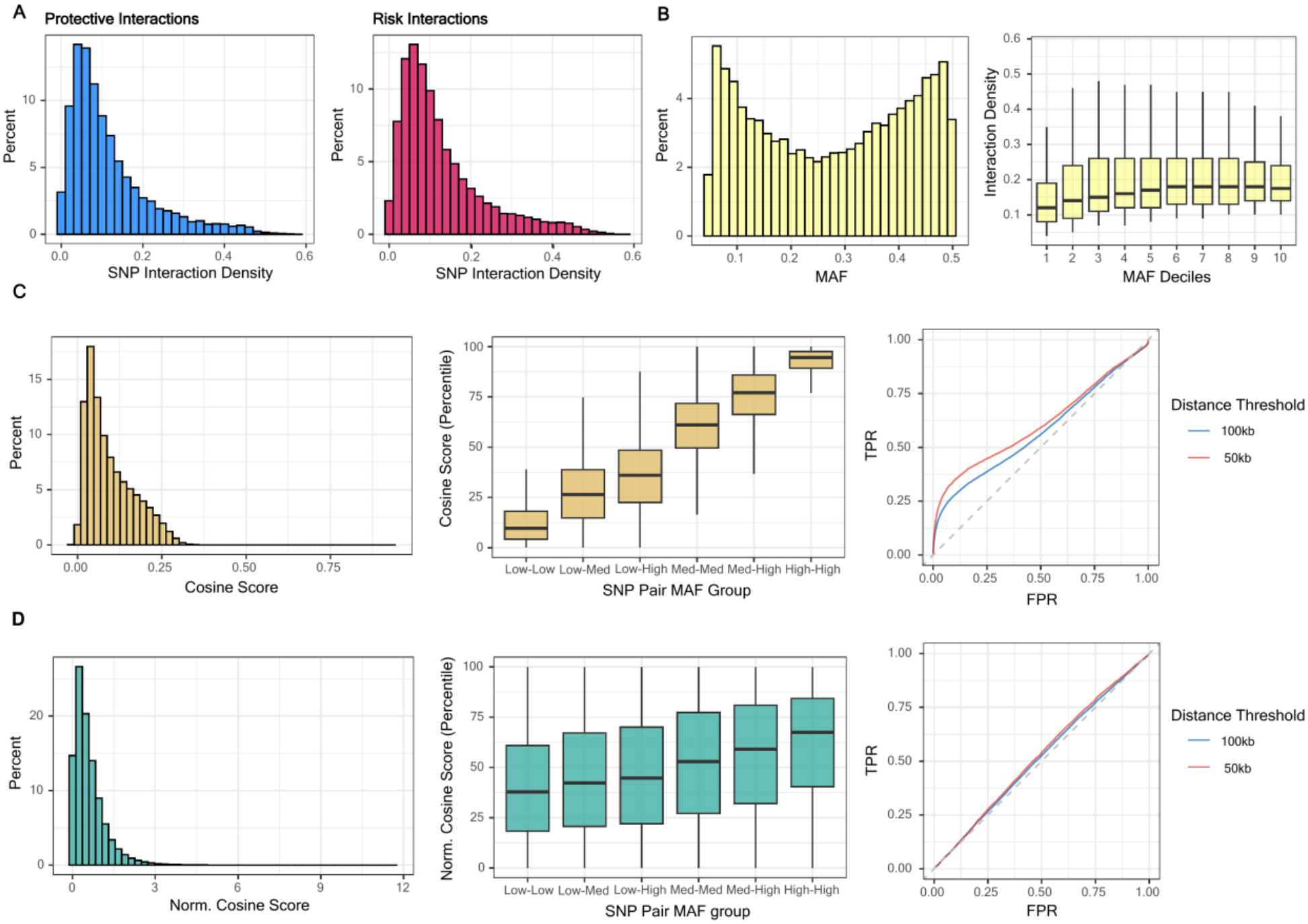
Normalized similarity scores account for minor allele frequency (MAF) and physical proximity bias. **A)** Sparsity of genetic interaction profiles. Histograms show the distribution of interaction densities for protective (left) and risk (right) interaction networks computed from the IPDGC cohort (see Methods for details). **B)** Influence of MAF on interaction density. The left panel shows the MAF distribution for SNPs used in the analysis. The right panel presents interaction density across MAF deciles (1-10, in ascending order), indicating that SNPs with lower MAF tend to have sparser interaction profiles. **C)** Effects of MAF and physical proximity on raw cosine similarity scores. The distribution of raw cosine similarity scores is shown on the left. The middle boxplot shows cosine similarity scores stratified by pairwise MAF categories. Each SNP is assigned a label: Low (bottom 30th percentile), Medium (30th - 70th percentile), or High (top 30th percentile). SNP pairs are grouped accordingly (e.g., Low-Low, High-High). Raw scores exhibit a strong bias related to MAF, with higher scores observed for SNP pairs with high MAFs. The ROC curve on the right evaluates the power of cosine similarity scores to predict physical proximity of SNP pairs. The curves show that raw scores have predictive power for SNP pairs located within 50kb or 100kb of each other, demonstrating a bias toward local SNP pairs. **D)** Effectiveness of normalization in reducing MAF and physical proximity biases. The left panel shows the distribution of normalized similarity scores, which are derived from raw cosine similarity values using a phenotype-permuted null background. The middle panel shows the more uniform score distribution across MAF groups in the normalized similarity network, and the right panel shows a lack of predictive power for physical proximity in the ROC curves.

Preliminary analysis of raw cosine similarity networks derived from BridGE-produced genetic interactions on the IPDGC PD cohort highlighted minor allele frequency (MAF) as a major source of bias. Specifically, SNPs with higher MAF have increased statistical power and, as a result, tend to have more genetic interactions passing the significance threshold, making their interaction profiles less sparse (Fig. 2B). To investigate whether this bias in the genetic interaction network density was also reflected in the cosine similarity scores, we tested the correlation between the combined MAF of SNP pairs and the distribution of the cosine scores. Indeed, we found that raw cosine similarity scores are highly MAF-dependent, with higher scores observed for SNP pairs containing SNPs with higher MAF (Fig. 2C - middle panel). In addition to this MAF bias, we observed an association between physical proximity of SNP pairs and elevated cosine similarity (Fig. 2C – right panel), indicating that without additional normalization, SNPs’ genetic interaction patterns partially reflect subtle linkage effects, even for SNP pairs encoded relatively far from each other (∼50-100kb).

To address these biases, the functional network is constructed by normalizing cosine similarity scores into Z-scores using interaction pair-specific null distributions derived from phenotype-label permutations (see Methods). We confirmed that this normalization substantially reduces the observed bias related to MAF (Fig. 2D, left, middle panels) and effectively removes inflation due to physical proximity (Fig. 2D, right panel), creating robust networks for downstream analysis.

### The IPDGC functional network is enriched for PD-relevant biological function

We first assessed the biological relevance of the normalized similarity network derived from the IPDGC cohort by evaluating its functional enrichment. Specifically, we tested whether SNP pairs with high profile similarity scores are linked to genes that are more likely to share a common Gene Ontology (GO) term, a relationship known as ’co-annotation’ (see Methods). Using the FLEX framework, we found the IPDGC-derived genetic interaction profile similarity network was significantly enriched for functional information, with the high-scoring SNP pairs being more likely to be co-annotated than random pairs (Fig. 3A). As a control, we also recomputed similarity networks for 20 instances of randomized phenotype labels and evaluated them, which resulted in lower (random) performance by a FLEX evaluation (Fig. 3A) (see Methods). These findings suggest that the precision of the real similarity network is substantially higher than the median random baseline, supporting the hypothesis that our similarity scores capture functional relationships among SNPs.

**Figure 3:**
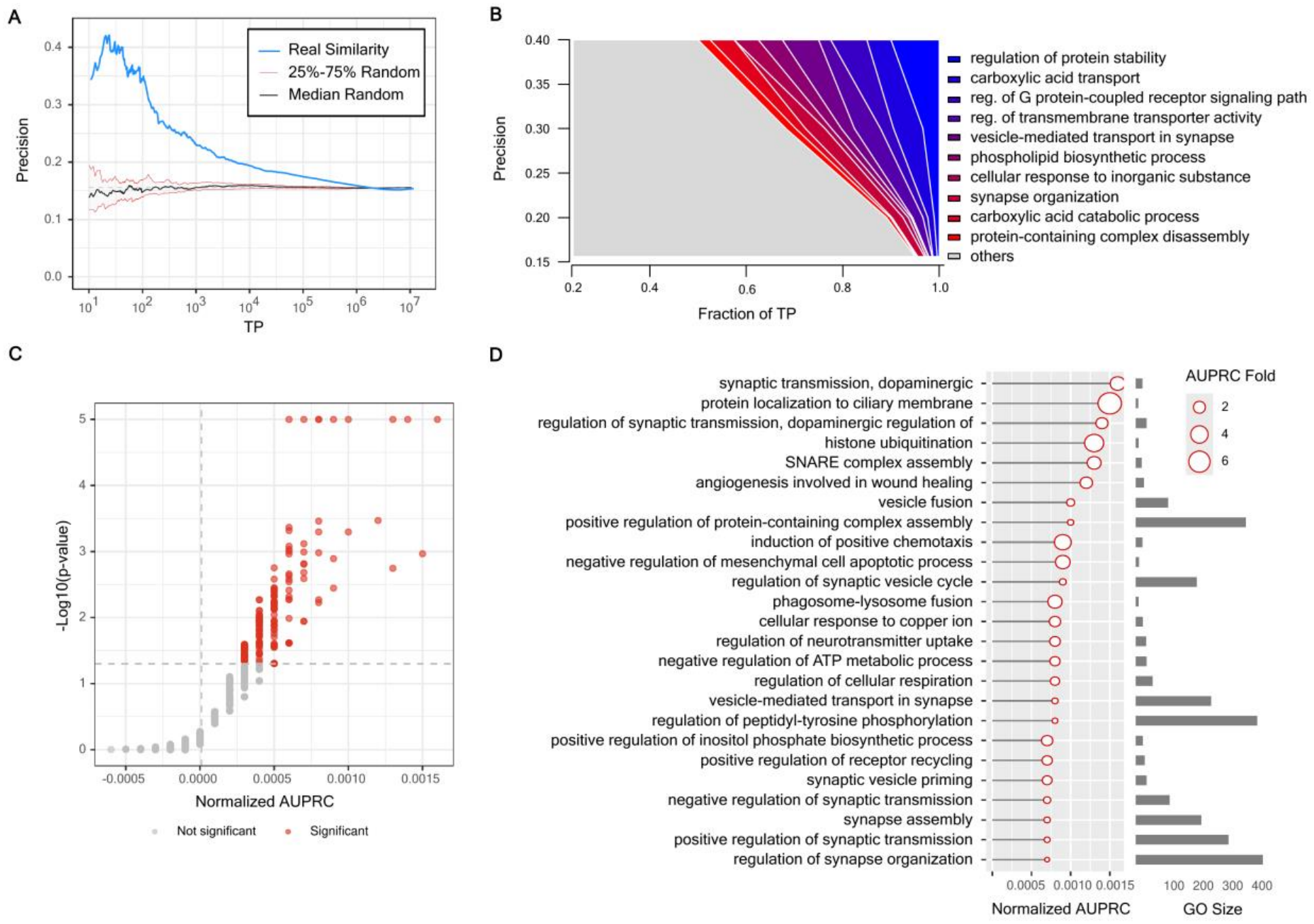
Functional similarity network constructed from the IPDGC cohort is functionally enriched. **A)** FLEX analysis shows enrichment for Gene Ontology (GO) co-annotations in the similarity network. The precision-recall (PR) curve shows the functional enrichment of the IPDGC similarity network. The curve for the real similarity network is compared to a random baseline (median PR curve and 25th-75th percentile range) derived from 20 phenotype-permuted networks. **B)** FLEX contribution plot highlights top GO terms that contribute to functional enrichment. This plot shows the relative fraction of true positive SNP pairs that are co-annotated by individual GO terms at each precision level. **C)** Statistical significance of GO term enrichment. Each point represents a GO term, plotted by its normalized area under the PR curve (AUPRC) on the x-axis and its empirical p-value (−*Log*_10_ scale; computed from randomized networks) on the y-axis. The red dots represent terms with a normalized AUPRC greater than 0 (equivalent to an AUPRCFold of 1) and a p-value of less than 0.05, which are considered significantly enriched. Terms with an empirical p-value of 0 are plotted at −*Log*_10_ = 5. **D)** Top enriched GO terms by normalized AUPRC from FLEX analysis. This bar plot highlights the top 25 GO terms ranked by normalized AUPRC. The circle size indicates AUPRC fold-enrichment relative to random (AUPRCFold), and the bar length on the right of the plot reflects corresponding GO term size (number of annotated SNPs).

Notably, several GO terms with known connections to Parkinson’s disease contributed substantially to the observed functional enrichment (Fig. 3B). We quantified this by measuring the number of pairs explained by each GO term amongst the high-scoring, co-annotated pairs (see Methods). The GO term “regulation of protein stability” contributes the most SNP pairs at the highest precision levels and has been implicated in the regulation of alpha-synuclein (α-syn), a hallmark protein in PD pathology [45]. Other terms with high contributions to the co-annotated pairs with known links to PD and neurodegeneration include “vesicle-mediated transport in synapse” [46], “phospholipid biosynthetic process” [47–49], and “synapse organization” [50–53]. The relevance of these top contributors to Parkinson’s disease and related biological mechanisms further supports the functional and disease-relevant structure of the similarity network.

In addition to tracking contributions from GO terms among the top-scoring SNP pairs, which can favor large GO terms, we also directly measured the predictive performance of the functional network for each of 4,826 total GO terms in the “biological process” ontology meeting our size selection criteria (>10 and <300 annotated genes). For each assessed GO term, we measured two size-adjusted, metrics: normalized area under the precision-recall curve (AUPRC) and AUPRC fold-enrichment over random AUPRC (AUPRCFold) (see Methods). An empirical p-value from the permutation analysis of randomized networks was calculated in addition to AUPRC-based metrics for each GO term to estimate the significance of their enrichment statistics relative to a random baseline (see Additional file 2 for per-GO term evaluation metrics). Based on these metrics, we identified a small set of GO terms that achieved strong predictive performance, defined as having a normalized AUPRC greater than 0 (equivalent to an AUPRCFold greater than 1) and an empirical p-value less than 0.05 (Fig. 3C).

Among the top-ranked GO terms by normalized AUPRC, many are central to dopaminergic signaling and synaptic function, which are key processes in PD pathophysiology (Fig. 3D). For example, “synaptic transmission, dopaminergic” is ranked first, and “regulation of synaptic transmission, dopaminergic” is ranked third. The loss of dopaminergic neurons and the resultant disruption of dopaminergic synaptic transmission are important characteristics in Parkinson’s disease, leading to motor and non-motor symptoms [54]. Other GO terms with links to PD are “SNARE complex assembly” [55], “vesicle fusion” [56,57], “regulation of synaptic vesicle cycle” [58,59], “vesicle-mediated transport in synapse” [60], and many other synapse-related GO terms. Together, these results suggest that genetic interaction profile similarity networks not only capture relationships amongst functionally related genes but are also enriched for Parkinson’s disease-relevant bioprocesses.

### High-confidence subnetworks reveal distinct disease modules

To further explore the functional information contained within the functional network, we extracted a high-confidence subnetwork containing the 500 top-scoring SNP pairs. We first sought to confirm that the network structure was driven by genetic interaction effects rather than strong single-variant association effects. We evaluated the relationship between marginal association strength and node degree in the top-500-pair graph and found a weak overall correlation (Fig. 4A). While most SNPs showed weak single-variant associations (measured by –log₁₀ p-value; see Methods), the two highest-degree hubs, rs2736990 and rs4690326, had a strong marginal signal (p < 10^-4^) and are linked to well-known PD genes. More specifically, rs2736990 is linked to the SNCA gene, and rs4690326 to DGKQ, GAK, IDUA, SLC26A1, and TMEM175. This region has been noted in previous studies and has been found to affect SNCA expression [61]. Thus, while SNPs with strong marginal effects do appear in our profile similarity network, many SNPs with relatively weak single association effects but strong interaction similarity are also well-connected in the network.

**Figure 4:**
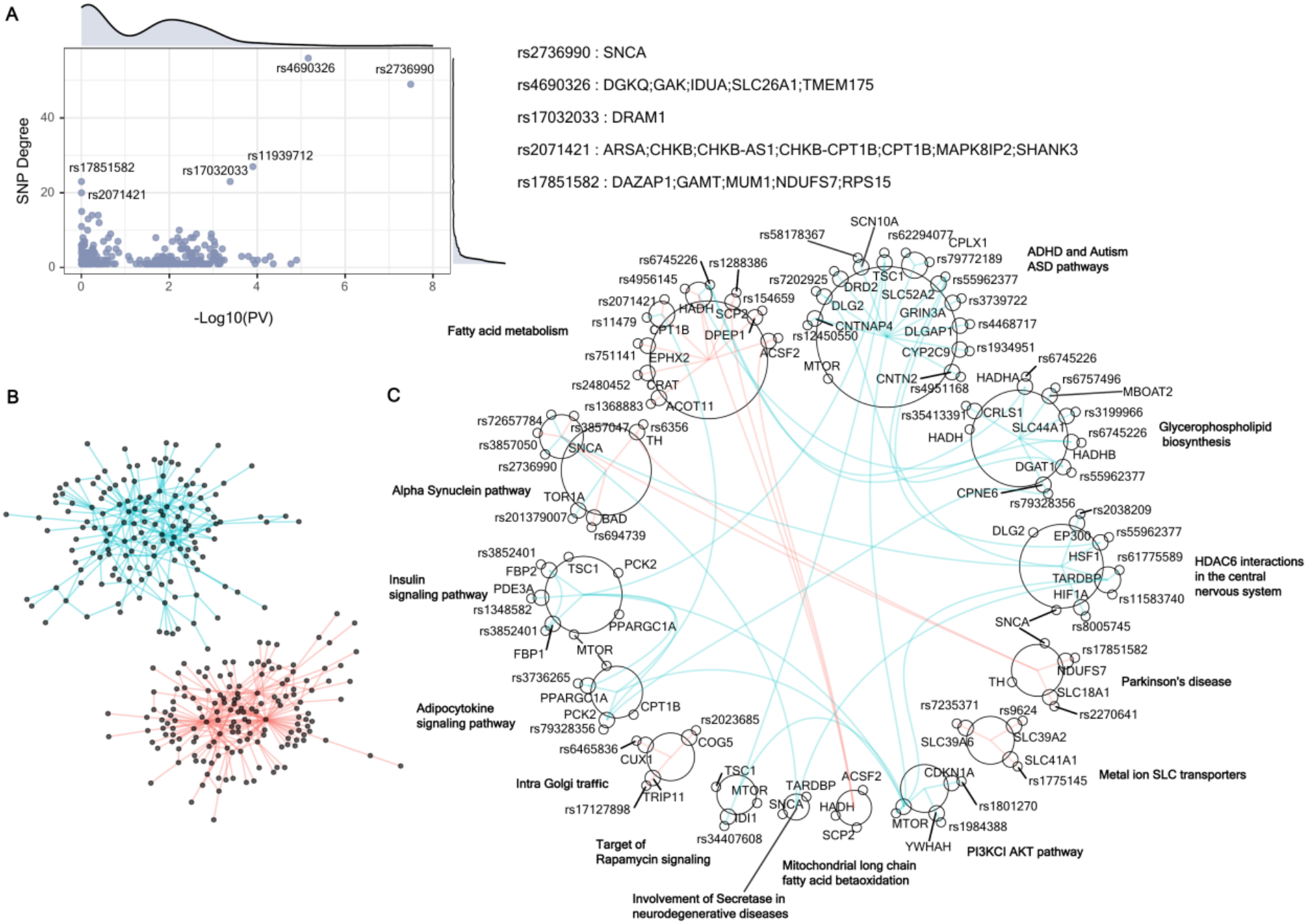
Top-ranked SNP pairs in the IPDGC functional similarity network reflect Parkinson’s disease-relevant biology. **A)** Relationship between network centrality and single SNP disease association. This scatter plot shows the node degrees (a measure of network centrality) versus the single-association effects (p-values from a hypergeometric test in −*Log*_10_ scale) of SNPs in the high-confidence subnetwork (top 500 similarity pairs as edges). SNPs with the highest degrees and the genes to which they are mapped are also shown. A weak overall correlation is observed (Pearson’s correlation coefficient = 0.23), with only the two highest-degree SNPs (rs2736990 and rs4690326) exhibiting strong marginal associations. **B)** Graph layout of the high-confidence subnetwork. This graph visualizes the top 500 SNP pairs based on similarity scores. Two large, isolated clusters are clearly separated, suggesting distinct disease modules. **C)** Parkinson’s disease-relevant pathway enrichments in the top subnetwork clusters. This circular graph visualization displays enriched pathways, their associated genes, and SNPs for each cluster from panel B. Large circles represent pathways, medium circles represent genes, and small circles represent SNPs. Edges between nodes indicate SNP-gene or gene-pathway membership. Edge colors correspond to cluster membership from panel B. Since each SNP is only shown once in the plot, edges can link a pathway to genes or SNPs from another pathway, indicating two pathways overlap.

Structurally, the high-confidence subnetwork (Fig. 4B) consisted of two disconnected, but internally densely connected, components. We performed pathway enrichment analysis on the genes linked to the collection of SNPs in each cluster (see Methods). Indeed, we found strong enrichments for both clusters (full results are provided in an additional Excel file [see Additional file 3]) including several pathways with established roles in Parkinson’s disease (Fig. 4C). Both clusters were enriched for SNPs linked to genes in the “Alpha Synuclein pathway” and “Fatty acid metabolism”, which are central players in PD. Pathways associated with alpha-synuclein are well-established as causally relevant to PD [62–66], and fatty acid metabolism is a fundamental metabolic process whose disruption contributes to the mitochondrial failure and neuroinflammation that drive neurodegeneration [67–71]. Aside from these two shared pathway enrichments, the two clusters exhibited enrichments for distinct collections of other pathways (Fig. 4C). The red cluster (Fig. 4B-C) exhibited enrichments for core bioenergetic failure mechanisms. It links the shared core pathways to the “Parkinson’s disease” and “Mitochondrial long chain fatty acid beta-oxidation” gene sets. These two gene sets implicate mitochondrial dysfunction and energy deficits as core drivers of PD. In contrast, the blue cluster (Fig. 4B-C) showed enrichment for broader cellular dysfunction mechanisms. It connects the same core pathways to a wide range of processes including metabolic signaling (“insulin signaling”), protein clearance (“HDAC6 interactions”, “Target of Rapamycin signaling”), and neuroinflammation (“adipocytokine signaling”). A key feature of this module is the significant enrichment of the “ADHD and Autism ASD pathways”, suggesting shared molecular mechanisms between these neurodevelopmental disorders, which could be driven by genes involved in dopaminergic signaling (DRD2), synaptic function and structure (e.g., DLG2, DLGAP1, CNTNAP4, CPLX1, GRIN3A), or the mTOR pathway (TSC1, MTOR) (Fig. 4C). The enrichment of these pathways is driven by a core set of genes with established roles in PD, including SNCA (alpha-synuclein), DRD2 (dopamine signaling), PPARGC1A (mitochondrial biogenesis), and key regulators of autophagy such as MTOR and TSC1 (Fig. 4C). The modularity of the functional network, along with the enrichment of shared and distinct pathways, several with relevance to PD, supports the utility of GWAS2Func. This suggests the network structure may provide clues to heterogeneous mechanisms underlying the disease.

### Predicting functional relationships with a graph attention network

The enrichment for known functional relationships we observed in the genetic interaction profile similarity network suggests that the existing functional information in the network could be used for predicting functions perturbed by SNPs. To test this possibility, we embedded the similarity network into a latent space using BIONIC [37], a recently developed method that applies the graph attention network (GAT) framework to semi-supervised biological network integration. This process generates a feature vector (embedding) for each SNP that encodes its functional context (see Methods). The model was trained using a semi-supervised approach, with its predictive power assessed using five-fold cross-validation (see Methods).

We first utilized the resulting SNP embeddings to train separate classifiers for each GO term. We then generated a predicted pairwise functional network in which each score represented the projected likelihood that two SNPs share at least one identical GO annotation, based on the probabilities from the trained classifiers (see Methods). When evaluated with FLEX, this BIONIC-processed network demonstrated improved precision in predicting pairs of SNPs with known functional relationships compared to the original similarity network, as shown by the precision-recall (PR) plot in Fig. 5A, indicating that the GAT module successfully propagated functional information from SNPs linked to well-characterized genes to other SNPs impacting related functions. Furthermore, the GO terms with the highest contribution from the BIONIC-processed network (Additional file 1: Fig. S1A) overlapped with those from the initial similarity network (Fig. 3B). Key terms such as “regulation of protein stability” and “synapse organization” remained top contributors, indicating that this model also successfully preserved the core functional signals from the original input data.

**Figure 5:**
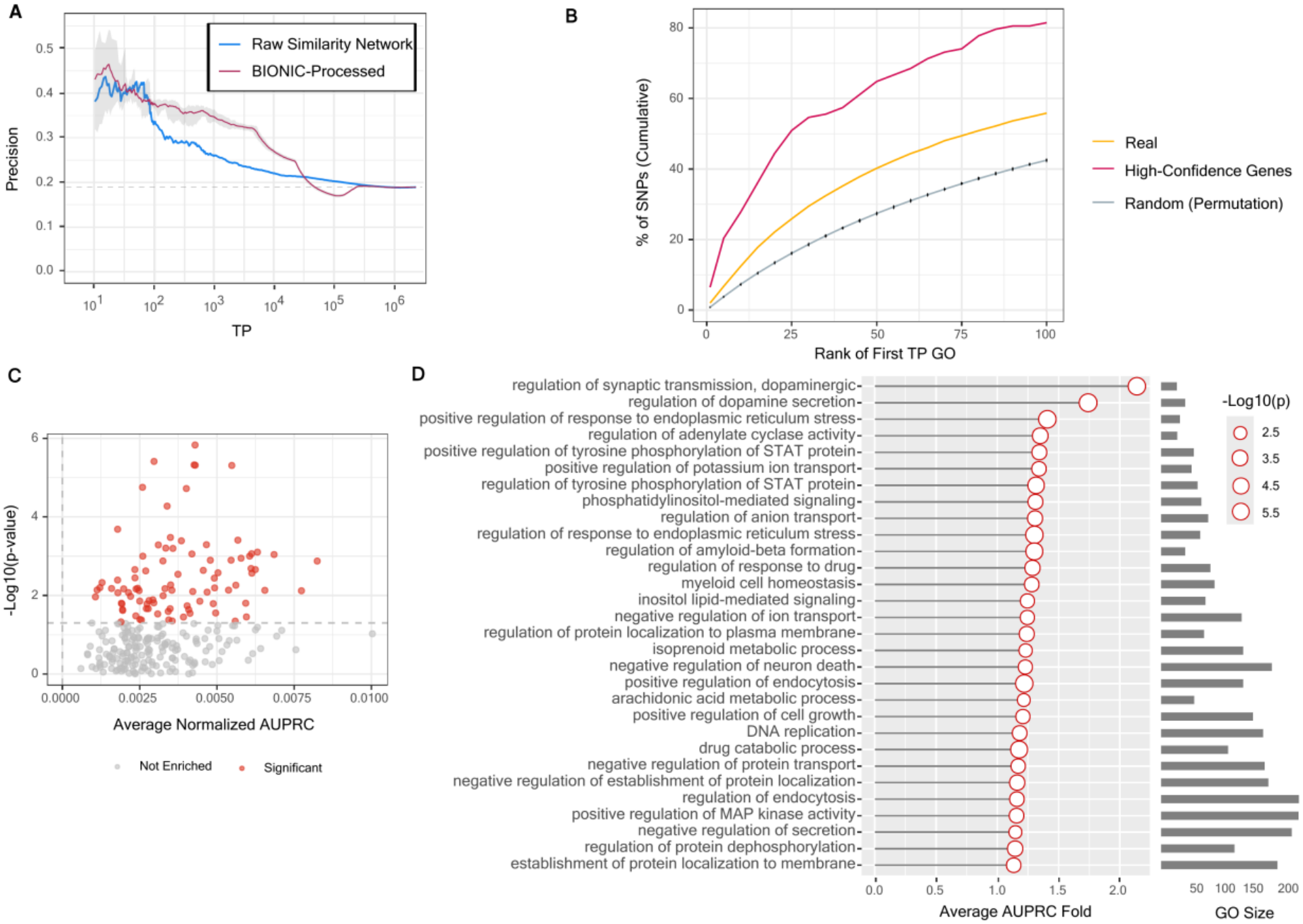
BIONIC learns functionally informative SNP embeddings from the IPDGC similarity network. **A)** FLEX analysis shows that the BIONIC-processed functional network has stronger enrichment for known functions relative to the original similarity network. The precision-recall (PR) plot shows the average functional enrichment of BIONIC-processed networks (red), with the gray area indicating the precision range across five independent runs, compared with the original similarity network (blue). BIONIC precision surpasses the original after the top ∼100 true positives. Only SNP pairs with both SNPs in the test set (masked GO labels) were evaluated in both networks. **B)** GO label prediction performance for individual SNPs. For each SNP, predicted GO terms are ranked by model-predicted probability. The cumulative percentage of SNPs with at least one correctly predicted GO term (true positive) among their top-k predictions is plotted. The model outperforms random predictions, and performance is even higher for SNPs mapped to high-confidence genes, those linked to the PD-enriched pathways shown in Fig. 4C. **C)** Evaluation of the prediction of individual GO terms. Each dot represents one GO term, showing its average normalized AUPRC across multiple runs and adjusted t-test p-value (testing whether the average is greater than 0, see Methods; −Log₁₀ scale). Red dots are significantly predicted terms (average normalized AUPRC greater than 0 and adjusted p-value less than 0.05). Only GO terms with adjusted p-values less than 1 are shown (see Additional file 1: Fig. S3 for the complete version). **D)** Top GO terms ranked by class-level prediction performance. The bar plot shows the top 30 GO terms, selected by adjusted t-test p-value and sorted by average AUPRC fold-enrichment over random (AUPRCFold) for visualization. Circle size reflects p-value significance (−Log₁₀ scale). Bar length on the right denotes GO term size (number of annotated SNPs).

### Predicting GO annotations for SNPs

We next evaluated the model’s ability to assign GO annotations to SNPs with held-out labels, a proxy for discovering functions impacted by unannotated variants. The performance of the model was evaluated by measuring the rank of the first correct GO label prediction for each SNP, assuming the SNP affects functions associated with the (held-out) linked gene, and comparing the resulting rank distribution to a permutation-based random baseline (see Methods). At all rank thresholds, real predictions outperformed random predictions (Fig. 5B). Across all test folds, 56% of SNPs had at least one correct GO term among their top 100 predicted labels (orange curve), compared to only 42% expected by chance (gray curve). This prediction accuracy increased substantially to over 80% (red curve) when we restricted the analysis to SNPs mapped to a set of high-confidence genes (all genes linked to at least one SNP in the subnetwork shown in Fig. 4B). Finally, to demonstrate the model’s utility for novel discovery, we also trained BIONIC on the full dataset to generate de novo GO predictions for all SNPs, including those not linked to any gene (>50kb from the start and end positions of the genes). The top 20 predicted SNPs for significant GO terms are available in a supplementary file [see Additional file 4].

We explicitly examined the predicted GO terms for SNPs linked to the SNCA gene because of its importance in Parkinson’s disease, as well as its involvement in the high-confidence sub-network (Fig. 4A) and highlighted pathway enrichments (Fig. 4C). Five SNPs linked to the SNCA gene passed our preprocessing and LD pruning pipeline and quality control steps prior to being included in the similarity network. Using the GWAS2Func approach, we made function predictions for all five of these SNPs using a model in which no annotations for SNCA were provided. The top-ranked GO terms predicted for these SNCA-associated SNPs predominantly implicate synaptic vesicle regulation and dopaminergic neurotransmission (Additional file 1: Fig. S2), which is consistent with α-synuclein’s known presynaptic role in SNARE-complex assembly and dopamine release [72–74]. These overlaps indicate the variants may converge on disrupting synaptic and neurotransmitter functions critical in PD. Predicted annotations outside these core processes, such as glial cell migration or circadian rhythm, suggest additional processes in which SNCA variants could influence neuroinflammation or non-motor symptoms [75–80]. Together, the functional predictions underscore plausible mechanisms by which SNCA-linked SNPs contribute to PD, emphasizing synaptic vesicle dynamics and dopamine signaling while also suggesting broader neurological effects. The fact that these functions can be recovered given no input information for the SNCA gene itself supports the utility of deriving functional networks from GWAS-derived interaction profiles.

We also explored predictions for less characterized SNPs to test the utility of using the GWAS2Func method on variants with little previous information. For example, the intergenic SNP rs754857 is located more than 50kb from the nearest gene and thus was not linked with a gene in any of our analyses. However, the GWAS2Func model makes high-confidence predictions for this SNP on the basis of its profile similarity, including the terms “negative regulation of neuron death” (GO:1901215, 0.86 median, 0.69 mean probability across multiple runs), “positive regulation of MAP kinase activity” (GO:0043406, median probability = 0.68, mean probability = 0.59), and “negative regulation of secretion” (GO:0051048, median probability = 0.56, mean probability = 0.57). The chromosomal context of rs754857 provides compelling biological plausibility for these predictions: the variant maps to the 5q34 band, which includes the densely clustered GABA-A receptor genes GABRA1, GABRA6, GABRB2, and GABRG2. These genes encode the subunits of the most abundant inhibitory ligand-gated chloride channel in the mammalian central nervous system [81]. GABA-A receptor-mediated inhibitory signaling suppresses excitotoxic neuronal death by counteracting glutamate-driven depolarization and intracellular calcium overload [82], directly connecting this chromosomal neighborhood to the negative regulation of neuron death. The function predictions associated with this SNP may indicate an impact on cis-regulation in this region.

### Evaluating GO-centric prediction performance

While the previous task focused on SNP-centric prediction, we next evaluated GO-centric prediction performance, focusing on each GO term individually. To do this, we measured how well the model’s ranked predictions for each GO term were enriched for the true set of associated SNPs by computing the area under the precision-recall curve (AUPRC) and normalizing it by class size (i.e., normalized AUPRC). We computed the average of each GO term’s normalized AUPRCs to aggregate the results from multiple runs and cross-validation sets (see Methods). We also applied a one-sample t-test to test if the mean of the normalized AUPRC values for each GO term was significantly greater than zero. The resulting p-values were then adjusted for multiple testing using the Holm-Bonferroni method (see Methods). The relationship between average normalized AUPRCs and adjusted p-values is shown in Fig. 5C. Only adjusted p-values less than 1 are plotted, as many p-values were adjusted to 1 in the multiple testing correction (see Fig. S3 for complete plot). Notably, the top 30 GO terms with the smallest adjusted p-values were highly enriched for known PD-related processes (Fig. 5D).

Most prominently, “regulation of dopamine secretion” and “regulation of synaptic transmission, dopaminergic” directly reflect the loss of dopaminergic signaling that defines PD pathology [83–86]. In parallel, “regulation of response to endoplasmic reticulum stress” and “negative regulation of neuron death” highlight the contribution of chronic ER stress and misfolded protein accumulation to neuronal death [87–95]. The enrichment of “regulation of amyloid-beta formation” suggests mechanistic overlap with Alzheimer’s disease, underscoring convergent pathways of protein aggregation in neurodegeneration. PD is increasingly seen as an amyloidogenic disorder: mechanisms that degrade amyloid precursor protein (APP) reduce Aβ levels [96–98]. “Positive regulation of endocytosis” further implicates vesicle trafficking defects, which is consistent with genetic evidence that clathrin-mediated endocytosis and synaptic vesicle recycling are disrupted in PD [99–103]. Finally, immune and signaling processes are captured by “regulation of tyrosine phosphorylation of STAT protein” and “regulation of protein dephosphorylation,” consistent with evidence that JAK/STAT activation and altered phosphatase activity modulate inflammation and dopamine receptor signaling in PD [104–106]. Together, these results highlight the convergence of dopaminergic neurotransmission, proteostasis, vesicle trafficking, and inflammatory signaling as core processes implicated in PD pathogenesis. Full evaluation results for all GO terms are available in Additional file 5.

### Integration of multiple genetic interaction similarity networks across independent cohorts improves functional signal

Our analysis of the IPDGC cohort demonstrated the possibility of deriving phenotype-relevant functional networks from a single cohort. After decades of progress by the human genetics community to identify and organize cohorts, for any given disease of interest, there are frequently many independent cohorts available, which is true in the case of PD. We reasoned that integrating genetic interaction profile similarity networks across independent cohorts for the same or related phenotypes could result in a stronger integrated functional network that combines complementary information across cohorts. To test this, we acquired three additional PD cohorts (NINDS, NGRC, and CIDR). These cohorts were all genotyped on Illumina platforms, and thus, we avoided any integration issues associated with genotype imputation across cohorts in the development and testing of the proposed GWAS2Func pipeline. The BIONIC GAT framework was originally designed to integrate heterogeneous networks, so it could be readily extended to support this application. We derived genetic interaction profile similarity networks from each of the three cohorts independently and then used BIONIC to generate joint SNP embeddings from the three networks. These joint embeddings, reflecting contributions from all three networks, were used to train classifiers to predict GO terms for SNPs, and a BIONIC-integrated functional network was then constructed from these predictions (see Methods). For comparison, we also evaluated the information content in the three independent genetic interaction profile similarity networks, prior to their input into the BIONIC integration process. We observed substantially weaker functional enrichment in the independent networks for these three cohorts relative to the IPDGC cohort (Fig. 6A), which may result from their smaller sample sizes. However, the integrated network derived from their joint BIONIC embedding showed substantially increased functional enrichment as measured through the ability to predict SNP pairs associated with held-out co-annotated genes (Fig. 6A). For example, this integration resulted in a ∼2-fold improvement in the maximum precision reached (Fig. 6A), suggesting BIONIC can be used to recover functional signals from noisy or weakly informative input networks derived from interaction-based GWAS analysis. To ensure this improvement was not a result of overfitting, we repeated the integration procedure using similarity networks derived from randomized phenotypes. These controls showed no functional enrichment (Additional file 1: Fig. S4), confirming that the observed enrichment in the real data reflects biological signals rather than an artifact of the semi-supervised integration pipeline.

**Figure 6:**
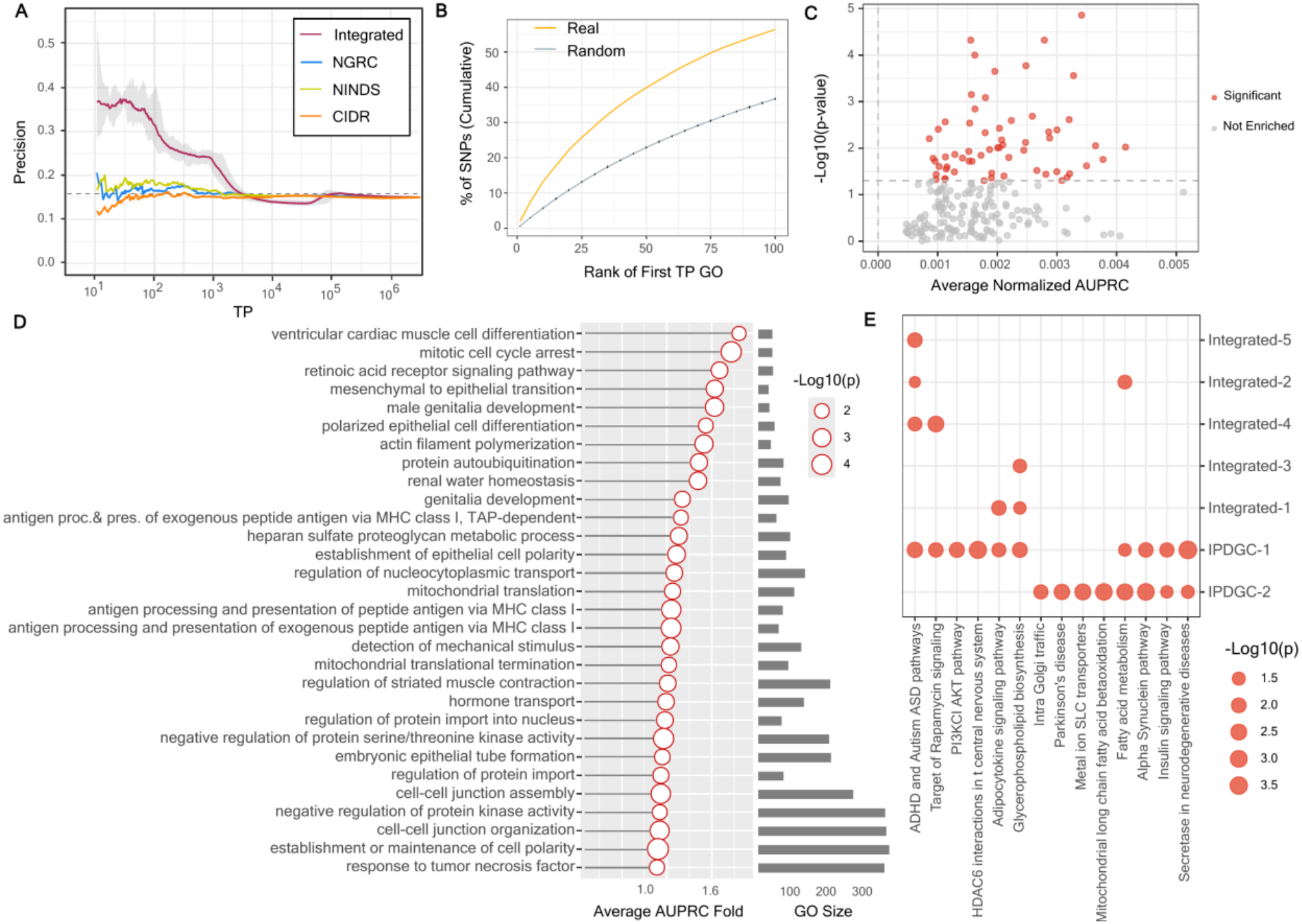
BIONIC integration of multiple similarity networks improves functional signal and preserves disease relevance. **A)** FLEX analysis shows that the BIONIC-integrated functional network has stronger enrichment than each of the original individual similarity networks. Precision-recall (PR) plot shows the average functional enrichment of the integrated SNP-SNP networks (red curve) generated using BIONIC embeddings learned from three smaller PD cohorts (NGRC, NINDS, CIDR), compared to the original unintegrated similarity networks. Evaluation includes only SNP pairs with both nodes masked in training. The integrated network shows significantly improved enrichment over input networks. **B)** GO label prediction performance for individual SNPs. This plot, which is made similarly to that in Figure 5B, shows that predicted labels from the integrated embeddings outperform random baseline predictions across all thresholds. **C)** Evaluation of the prediction of individual GO terms. This plot is made similarly to that in Figure 5C. The red dots represent terms with an average normalized AUPRC greater than 0 and an adjusted t-test p-value of less than 0.05, which are GO terms considered significantly predicted. **D)** Top GO terms ranked by class-level prediction performance. The bar plot shows the top GO terms, selected by adjusted t-test p-value and sorted by average AUPRC fold-enrichment over random (AUPRCFold) for visualization. Circle size reflects p-value significance (−Log₁₀ scale). Bar length on the right denotes GO term size (number of annotated SNPs). **E)** Shared PD-relevant pathway enrichments between IPDGC network (similarity network) and the high-confidence predicted SNP pairs from the 5 independent BIONIC-integrated networks. The analysis focuses on the 14 PD-relevant pathways identified in Figure 4C. It illustrates that 5 of these pathways, enriched in the clusters of IPDGC top sub-network (“IPDGC-1”, “IPDGC-2”), also emerge in the communities detected from the top integrated networks (“Integrated-1”, …, “Integrated-5”), demonstrating biological consistency.

### Predicting GO annotations with integrated embeddings

We further analyzed the learned SNP embeddings using the same evaluation procedures as in the IPDGC cohort analysis. Despite originating from lower-quality similarity networks, these embeddings enabled accurate GO term prediction for SNPs at levels comparable to the IPDGC embeddings (Fig. 6B). The evaluation of GO term prediction performance (predicting SNP assignments to GO terms) resulted in a similar distribution of normalized AUPRCs to the analogous task for the IPDGC cohort, but with fewer GO terms passing the significance test of adjusted t-test p-value < 0.05 (Fig. 6C, Additional file 1: Fig. S5). The top-scoring GO terms (Fig. 6D) were functionally relevant to PD but generally broader than those from the IPDGC-specific network. Still, they captured core PD mechanisms, including cytoskeletal and vesicle trafficking dysfunction (“actin filament polymerization” [107,108], “establishment or maintenance of cell polarity” [109,110], “cell-cell junction assembly” [111–113]), neuroinflammation and immune activation (“antigen processing and presentation of peptide antigen via MHC class I” and other similar GO terms [114,115], “response to tumor necrosis factor” [116–118]), protein quality control and mitochondrial dysfunction (“protein autoubiquitination” [119]), cell-cycle regulation (“mitotic cell cycle arrest” [120,121]), kinase signaling (“negative regulation of protein kinase activity” [122], “negative regulation of protein serine/threonine kinase activity” [93]), nuclear transport and gene regulation (“regulation of nucleocytoplasmic transport” [123], “retinoic acid receptor signaling pathway” [124]).

We also trained the model on these datasets using all SNP-GO annotations, including SNPs not near genes (> 50kb). The top 20 predicted SNPs for each significantly predicted GO term, from the SNPs included in this integration analysis, can be found in an additional Excel file [see Additional file 6], and full class-level evaluation results for all GO terms are available in Additional file 7.

### Disease-relevant modules in integrated subnetworks

Finally, we examined the top subnetwork from the integrated pairwise functional network, which was constructed by finding high-confidence SNP pairs from the integrated networks resulting from the five BIONIC runs (see Methods). A total of 369 SNP pairs were consistently in the top scoring pairs across the five networks, and those were selected as the top subnetwork. Unlike the IPDGC network, where edges reflected normalized cosine similarity between interaction profiles, edges here represent predicted functional links. This subnetwork was analyzed using the same approach as for the IPDGC similarity network. We began with the contribution of individual genes and SNPs to the top predicted functional pairs (Additional file 1: Fig. S6A), revealing distinct gene-level contributors compared to the IPDGC subnetwork. Among the prominent SNPs, rs12502247, mapped to ANK2, participated in 17 pairs. The ANK2/CAMK2D region has been identified as a PD risk locus in a large GWAS meta-analysis [125], and ANK2 encodes ankyrin-B, a protein that links membrane proteins to the cytoskeleton [126]. Its prominence in the integrated subnetwork, despite a modest marginal association in the cohorts analyzed, suggests that the network captures disease-relevant loci through their shared interaction profiles. LHPP and FAM53B genes, both linked to the SNP rs3740537, were also found in many of the high-confidence pairs. Both genes have been associated with brain volume and cognitive functions [127–129]. Finally, similar to the IPDGC subnetwork, analysis of SNP-level marginal effects confirmed that the degree in the integrated subnetwork was not driven by single-variant association effects (Additional file 1: Fig. S6B).

At the pathway level, the analysis revealed notable overlap between the integrated and IPDGC subnetworks. The resulting subnetwork was densely connected, with no isolated clusters (Additional file 1: Fig. S6C); therefore, pathway enrichment was performed on densely connected communities (see Methods). A comparison with pathways enriched from the IPDGC subnetwork showed that of the 14 PD-relevant pathways enriched in the IPDGC, 5 were also enriched in the integrated network, derived from three independent cohorts (Fig. 6E, Additional file 1: Fig. S6C; full results presented in an additional Excel file [see Additional file 8]). Among these shared pathways, the most striking enrichment in the integrated subnetwork was the “ADHD and Autism ASD pathways” gene set. This gene-set represents multiple neurological conditions with shared genetic architecture and common biological mechanisms with PD, such as dopaminergic dysfunction, that are relevant across several neurological disorders [130–134]. Importantly, we also found that “fatty acid metabolism” and “glycerophospholipid biosynthesis”, two foundational pathways from the IPDGC analysis, were preserved in the integrated subnetwork. Notably, this enrichment is driven by a distinct set of genes compared to the IPDGC analysis, highlighting novel contributors from the integrated cohorts. Some of the driver genes of the pathway enrichments are also associated with Parkinson’s disease, or highly relevant to core PD biology, including SCN2A and SCN3A [125], as well as PRR5 (mTOR signaling) [135].

Overall, these results demonstrate that despite differences in sample composition, genotyping platforms, and cohort-specific signals, integration of multiple weakly informative similarity networks can reveal biologically meaningful patterns that are robust to noise and capable of highlighting both shared and novel functional drivers of complex disease.

## Discussion

We presented a novel approach for constructing genetic interaction-based functional networks using GWAS data and demonstrated its ability to uncover disease-relevant biology. We investigated the functional networks constructed from several Parkinson’s disease cohorts and discovered that a well-powered study design, such as the large IPDGC cohort, yields a functional network highly enriched for PD-relevant biology. We demonstrate that GWAS2Func can also be used to integrate networks from multiple cohorts derived from a common phenotype using a semi-supervised GAT model and transform them into a shared latent space. The resulting integrated functional network yielded a significant improvement in functional enrichment over the weaker input networks. Furthermore, we showed that the model’s integrated SNP embeddings can be used to predict functional annotations for SNPs.

Our findings highlight the potential of translating biobank genotype and phenotype data into rich, disease-relevant functional information about genes. We focused on Parkinson’s disease here, but the functional network generation and integration process generalizes. This approach could be readily applied to a diverse collection of traits given the corresponding genotype/phenotype data (e.g., large biobanks such as All of Us or UK Biobank). Based on our results for PD, we expect that the resulting networks could reveal functional relationships amongst variants across diverse functional neighborhoods. One of the key challenges in understanding human biology is the diversity of tissue and cellular contexts. Approaches such as the one we propose here can be used to translate population-level genotype and phenotype data into a detailed understanding of gene function across a range of disease-relevant tissue and cell contexts.

Another important potential future application of our approach is the annotation of genetic variants. Understanding which variants are deleterious and gaining clues about which cellular functions are perturbed by variants remains a major challenge in human genetics. There are a variety of methods developed that use a range of different types of information for variant interpretation, including leveraging information from evolutionary conservation, population frequency, and protein structure information. Our results suggest that variant similarity across phenotype-derived interaction effects may be useful for detecting variants with strong effects or putting variants into the context of the broader functions they perturb. Importantly, the prominent variants in the interaction similarity network frequently do not exhibit strong marginal effects; therefore, this approach provides valuable new perspective.

There are several important limitations of the GWAS2Func method. First, because the network is based on variant-level interactions, the construction of the interaction network is a key bottleneck in terms of computational complexity. In the formulation presented here, we computed interactions between all pairs of input variants, which is feasible for collections of ∼20-50k variants in standard computing environments. Thus, given a standard genotyped population cohort, variants need to be pre-selected for profile similarity analysis. Future versions of our method could approach this differently to improve scaling for a broader set of input variants. For example, the approach could be modified to construct interaction profiles for a more comprehensive set of variants but limit the features of those profiles to a smaller, selected set of variants. This asymmetric approach would still provide information about interaction similarity but would avoid the quadratic complexity as a function of the number of input variants. Another possible future direction to address this complexity is to aggregate variant-level genotype information into gene-level effects so that similarity networks could be constructed on gene features. This will require additional method development.

In addition to the complexity limitation, as with all population genetics-based analyses, interpretation of interaction signal for any given variant is complicated by linkage effects. Resolving the causal genetic variation driving any observed clustering or prediction of function may require more detailed approaches, for example, those designed for fine-mapping of single-variant signals. Finally, the semi-supervised portion of our approach depends on functional annotations for genes and our ability to associate at least a subset of variants to their corresponding genes. The quality and completeness of the gene annotations themselves and the mapping of variants to genes will affect the performance of the approach. Our current variant-gene mapping is based on genomic neighborhood (50kb window), but this could be updated to incorporate more detailed variant-gene mapping information (e.g., annotations or data for regulatory regions). Similarity network patterns for variants outside of genic regions (e.g., in regulatory regions) can still be interpreted, but without variant-gene mapping information, they do not contribute to the supervised input to the network embedding.

## Conclusions

GWAS2Func provides a framework for translating genetic interaction signals in GWAS data into functional relationships among variants. Applied to Parkinson’s disease, the resulting networks captured disease-relevant biological processes and supported prediction of functional annotations for SNPs. Integrating networks from independent cohorts strengthened functional signals that were weak in individual datasets. These results demonstrate that genetic interaction profiles derived from population cohorts contain useful information about gene function, including for variants with weak marginal associations.

An important future direction is to apply GWAS2Func to a broad collection of traits represented in large biobanks. Comparing and integrating the resulting functional networks could reveal relationships shared across traits, as well as those specific to particular phenotypes, providing complementary views of diverse biological processes. Together, these networks could support a more comprehensive understanding of human gene function and the cellular pathways through which genetic variation influences complex traits.

## Methods

### Data

We developed and evaluated our method using four Parkinson’s disease GWAS datasets, all obtained from the database of Genotypes and Phenotypes (dbGaP). The primary study cohort was the International Parkinson’s Disease Genomics Consortium (IPDGC) dataset (phs000918.v1.p1 [41]), which comprised 11,402 individuals (5,540 PD cases and 5,862 controls) with 267,607 SNPs. We also applied our method to the following cohorts: a dataset from the National Institute of Neurological Disorders and Stroke (NINDS) (phs000089.v3.p2 [42]), with 1,741 individuals (940 cases and 801 controls) and 545,066 SNPs; a dataset from the Center for Inherited Disease Research (CIDR) (phs000126.v1.p1 [44]), with 1,767 individuals (900 cases and 867 controls) and 344,301 SNPs; and a dataset from the NeuroGenetics Research Consortium (NGRC) (phs000196.v2.p1 [43]), with 3,986 individuals (2,000 cases and 1,986 controls) and 1,012,895 SNPs. All participant and SNP counts are reported prior to quality control procedures.

### Data preprocessing and quality control

The datasets were preprocessed using standard GWAS quality control measures to assure data quality and reduce the impact of common confounding factors in GWAS. We followed the quality control procedures described in [32], which are briefly summarized here. This initial quality control pipeline was applied to each of the four datasets. The approach involved filtering SNPs based on minor allele frequency (PLINK [136,137] parameter: --maf 0.02), missing genotype rate (PLINK parameter: --geno 0.02), and deviation from Hardy-Weinberg equilibrium (PLINK parameter: --hwe 0.000001) [138,139]. Individuals with a missing genotype rate > 0.02 (PLINK parameter: --mind 0.02) were also removed. Related individuals were excluded based on genomic similarity (identity-by-descent, PLINK parameter: --genome; PI_HAT > 0.2). Furthermore, to identify and remove sample outliers, Multidimensional Scaling (MDS) was performed on a set of LD-pruned autosomal SNPs. Individuals identified as outliers based on the MDS plot were removed from subsequent analyses. Population stratification was also controlled by matching cases and controls based on genetic similarities. This was accomplished using PLINK’s identity-by-state clustering method (PLINK parameter: --cluster --cc --mc 2).

Linkage disequilibrium (LD), if not controlled for, can complicate the interpretation of similarity in genetic association or genetic interactions relative to a phenotype of interest. To avoid issues introduced by LD, for each dataset analyzed, SNPs were first pruned based on their genetic correlations. The IPDGC dataset was genotyped using the specific NeuroX Targeted SNP Array, and the SNP pruning was done independently (PLINK parameter: --indep-pairwise 50 5 0.2). The SNP pruning for the other three datasets (NINDS, CIDR, and NGRC) was done on their common SNPs (PLINK parameter: --indep-pairwise 50 5 0.05).

### Transferring gene-based functional annotation to SNP-level labels

To enable functional interpretation of our SNP-level data, we transferred established gene-based functional annotations to SNPs. The primary annotations used were Gene Ontology (GO) terms [33,34] and the curated canonical pathways (“c2.cp.v2024.1.Hs”) from the Molecular Signatures Database (MSigDB) [140–142]. SNP-to-gene mapping was performed based on genomic proximity using the GRCh38 reference genome assembly [143,144]. A SNP is assigned to a gene if it is located within 50 kb of the gene’s start or end position. A SNP could be associated with multiple genes, and some SNPs are not associated with any genes. This mapping enabled the transformation of gene-based functional annotations to SNP-based annotations, which allowed for the functional evaluation of GWAS data.

### Computing genetic interaction scores

The BridGE [32] pipeline was used for computing interaction scores. SNPs were coded as 0, 1, or 2, indicating the number of minor alleles at each locus. Then, they were binarized to 0 and 1 under two disease models (recessive and dominant). A hypergeometric-based method (mhygeSSI) was utilized to measure the disease-specific genetic interactions. Specifically, this involved testing for recessive-recessive, dominant-dominant, and recessive-dominant interactions between SNP pairs. These interactions were categorized as either *protective* (decreasing the risk of disease) or *risk* (increasing the risk of disease). Finally, the interactions identified across all three model types were integrated to construct two comprehensive SNP-SNP interaction networks: one for protective interactions and one for risk interactions. The mhygeSSI method assigns an interaction score of 0 to SNP pairs lacking nominal significance (p < 0.05), which in most cases, results in a sparse genetic interaction network (∼8% density).

### Constructing profile similarity network

Given the sparsity of the genetic interaction networks, we used cosine similarity to measure genetic interaction profile similarity. To capture both protective and risk-associated interaction data in profile similarity scores, we concatenated the protective interaction and risk interaction matrices (Fig. 1). To ensure the protective and risk interactions were on the same scale and that neither type of interaction solely drives the similarities, prior to concatenation, we standardized the interaction scores within each SNP’s protective and risk interaction profiles independently (mean=0, standard deviation=1). Cosine similarity was then applied to all pairwise genetic interaction profiles, resulting in SNP-SNP pairwise cosine similarity scores.

We then generated 20 randomized genetic interaction networks with randomly permuted phenotype labels, and the cosine similarity scores derived from these random-label networks were subsequently used to normalize the original cosine scores.

Specifically, the normalization procedure is as follows: Let 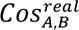 be the observed cosine similarity for SNP pair *A-B* in the original data. 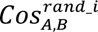 is the resulting cosine similarity of SNPs A and B from the *i-*th permutation from a total of *R* permutations. Then, the initial Z scores were computed as follows:

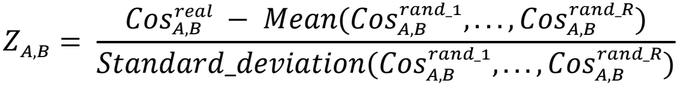

The Z-score of an SNP pair can become large if the standard deviation of the random cosine scores is near zero, even if the observed cosine similarity is small. To address this, we added an additional term *S*_0_ to the denominator, as previously described in [145]. The final normalized profile similarity score for SNP pair A-B *Ẑ_A_*_,*B*_ (corrected Z score) is:

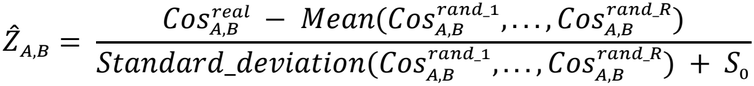

We also eliminated negative Z scores by setting them to zero, as our analysis focused on investigating functional relationships characterized by positive similarities.

### Evaluating association of scores with MAF and LD

To ensure profile similarity networks were not biased by minor allele frequency (MAF), we evaluated the association between properties of the similarity network and MAF. For each SNP pair, we defined a categorical metric to preserve MAF data for each SNP. Single SNP MAFs were classed as low (< 30th percentile), medium (30th–70th percentile), or high (> 70th percentile) based on the dataset-specific MAF distribution. SNP pairs were then classified into six possible “MAF groups” based on their individual MAF classes: Low-Low, Low-Medium, Low-High, Medium-Medium, Medium-High, or High-High.

After assigning SNP pairs to MAF groups, we evaluated the trend of profile similarity scores from low MAF to high MAF categories before and after the z-score normalization procedure. To ensure an unbiased comparison, we first converted the original and z-score-normalized cosine profile similarity scores to percentiles of their respective overall score distribution, then used box plots to visualize their distribution across the six MAF groups (Figure 2C-D).

The association between pairwise scores and linkage disequilibrium is another factor to consider when evaluating the scores. Despite prior LD pruning during data processing, residual LD may still inflate similarity scores for SNPs closer together due to correlated genotypes. To determine if SNPs in weak LD exhibited increased profile similarity, we used a binary classifier, using pairwise scores as decision thresholds, to predict pairwise SNP distance based on their similarity scores. More specifically, we constructed two binary classification tasks: one in which SNP pairs on the same chromosome and at most 50 kilobases (kb) apart were labeled 1 (positive) and others 0 (negative), and another where pairs with a maximum distance of 100 kb were labeled 1 and others 0. The power of the pairwise scores in predicting SNP pairs belonging to these two classes was then assessed using a ROC (Receiver Operating Characteristic) curve (Fig. 2C-D, right panels). The unnormalized profile similarity measures showed a bias towards SNPs co-located near each other, but this signal was no longer present after normalization.

### Functional evaluation of the genetic interaction profile similarity network with FLEX

Gene Ontology (GO) [33,34] annotations were used as a basis for evaluating the functional information contained in the genetic interaction profile similarity networks we constructed. Evaluations were completed using the FLEX pipeline [35]. FLEX quantifies the functional information in a gene-pair dataset and analyzes its functional diversity. The FLEX pipeline contains multiple standards, including the GO standard. However, the GO standard employed in FLEX is at the gene level, and by default, FLEX measures functional enrichment of gene pairs. To adapt this, we converted the default FLEX GO standard from the gene to SNP level. FLEX was then applied, examining all possible SNP combinations and assigning a co-annotation label to a pair if the two SNPs map two genes co-annotated to the same GO term.

The genetic interaction profile similarity network was evaluated from multiple perspectives. Overall functional enrichment was investigated by creating a precision-recall (PR) curve with FLEX, using the converted SNP-level GO co-annotation labels. The diversity of true-positive pairs was also investigated through the use of a FLEX contribution structure plot, which displays the GO terms contributing the largest number of true positive (co-annotated) SNP pairs at various precision levels (see Fig. 3B). Aside from the overall predictive performance and its diversity, we also directly measured predictive performance of individual GO terms. The functional enrichment of each evaluated GO term was measured by calculating the area under the precision-recall curve (AUPRC) for the PR curve derived from the single GO term standard, in which SNP pairs are co-annotated only if both SNPs are in the GO term under consideration. Precision-based metrics such as AUPRC are affected by the size of the GO term because this determines the relative balance of positive to negative examples. GO terms with a large number of annotated genes (and associated SNPs) have a higher random background performance, and thus, comparing them to smaller GO classes using AUPRC can be misleading. To correct for such bias, we normalized the AUPRC for each GO term to account for class size, as follows.

First, let *AUPRC_i_* be the observed AUPRC calculated for GO term *i*. We then defined an expected random AUPRC, denoted as *null*_*AUPRC_i_*, for each GO term. This *null*_*AUPRC_i_* represented the proportion of SNP pairs expected to have both SNPs within GO term *i* by chance, considering only pairs where at least one SNP is annotated to GO term *i*. It was calculated as:

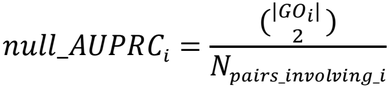

where |*GO_i_*| is the number of SNPs annotated to GO term *i*, and *N_pairs_*__*involving*_*i*_ is the total number of unique SNP pairs where at least one of the two SNPs belongs to GO term *i*. Next, the difference between the observed *AUPRC_i_* and this expected random baseline, *diff*_*AUPRC_i_*, was computed:

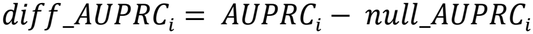

Finally, this difference was normalized to obtain *norm*_*AUPRC_i_*, which scaled the observed improvement (*diff*_*AUPRC_i_*) relative to the maximum possible improvement over the random baseline (1 − *null*_*AUPRC_i_*):

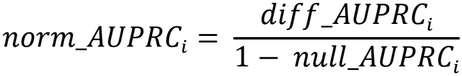

This *norm*_*AUPRC_i_* provided a class size-adjusted measure of enrichment for each GO term *i*.

Another metric used for measuring the functional enrichment of a GO term is AUPRCFold. It was calculated as follows:

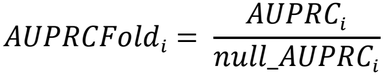

AUPRCFold provides a more direct estimate of fold-enrichment of AUPRC, although it could be skewed towards smaller GO terms because their *null*_*AUPRC* is generally smaller.

An empirical p-value was measured for each GO term by considering its AUPRC, size, and a permutation-based null distribution. We used the previously generated random interaction networks for normalizing cosine similarity scores to compute a set of random profile similarity scores. We then calculated the AUPRC for all GO terms across all random networks. This produced a null distribution of AUPRCs. Because AUPRCs are impacted by class size, we only considered random AUPRCs of GO terms with similar class sizes when calculating p-values for each GO term. We denoted *GO* as the set of all GO terms and |*GO_g_*| as the number of SNPs in the GO term *g*, and then computed the percentile rank of the size of GO term *g*:

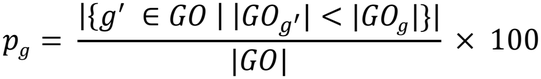

When computing a p-value for each GO term, we only considered random AUPRCs of GO terms that were in a percentile window *W_g_* based on the GO class sizes:

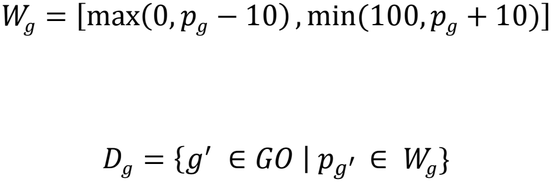

Here *D_g_* is the set of GO terms in the ±10 percentile window centered around the percentile rank of the size of the GO term *g*. A p-value is computed by:

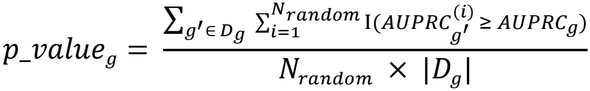

where *AUPRC_g_* is the observed AUPRC for the GO term *g* for which p-value is being calculated, 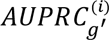 is the AUPRC of a GO term *g*^′^ (from the comparable size set *D_g_*) in the *i*-th random permutation, *N_random_* is the total number of random permutations performed, and *I*(⋅) is the indicator function (evaluating to 1 if the condition is true, and 0 otherwise).

This was the p-value for each GO term *g* based on its AUPRC and the random AUPRCs of GO terms with similar sizes from *N_random_* permuted networks.

### Single SNP association effects

The association between each single SNP and the phenotype was evaluated with a one-sided hypergeometric test, applying both dominant and recessive genetic models. P-values derived from the hypergeometric tests for each model were transformed using −*Log*_10_(*pv*). The maximum value resulting from either the dominant or recessive model was taken as the single SNP association strength for each SNP. Single association effects of SNPs from multiple cohorts (in the case of analyzing multiple GWAS cohorts) are aggregated by taking the minimum (maximum in −*Log*_10_ scale) of their p-values in the corresponding cohorts.

### Functional enrichment analysis of high-similarity subnetworks

We explored the high-confidence subnetworks of the networks (functional networks and the integrated network) we generated. For functional networks, the top 500 edges (SNP pairs with the highest scores) were included in this subnetwork. For the networks predicted from the latent embeddings, the subnetwork was constructed differently to account for the non-deterministic behavior of BIONIC. The GAT module was run five times separately, with identical input data and parameters, and the subset of top ∼10,000 edges from each resulting integrated network was recorded. A SNP pair was added to the high-confidence subnetwork if it appeared in the subset of the top pairs in at least four of the five networks.

The first step of analysis was to identify clusters within each subgraph. Two alternative methods for clustering were utilized based on the overall subgraph structure. If a subgraph had multiple, disconnected components, each partition was treated as a cluster. Otherwise, communities were identified and considered as clusters. Communities were defined as subsets of vertices and edges with dense internal connections but limited external connections. The Girvan-Newman algorithm [146] was used for community detection.

After finding clusters, pathway enrichment analysis was performed on clusters with at least five SNPs. The significance of enrichment for each pathway within each cluster was determined by a one-sided hypergeometric test p-value:

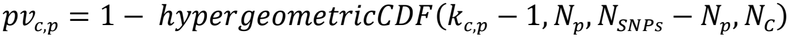

where *N_p_* is the number of SNPs in the pathway *p*, *N_C_* is the number of SNPs in the cluster *c*, *N_SNPs_* is the total number of SNPs in the network (functional network or the integrated network), and *k_c_*_,*p*_ is the number of SNPs shared between the cluster *c* and pathway *p*.

### BIONIC-based network integration and functional analysis

To integrate the profile similarity networks from multiple cohorts, we employed BIONIC (Biological Network Integration using Convolutions) [37] with several updates to the approach. Our application of and updates to BIONIC are described in the section that follows and are grouped into the following steps: first, generating functionally informed SNP embeddings; second, using the embeddings to predict Gene Ontology (GO) term membership; and finally, evaluating these predictions at both the individual GO term level and the network level.

#### Overview of BIONIC for network integration

We used BIONIC to integrate multiple profile similarity networks and derive SNP-function predictions. In the integration process, BIONIC, a graph convolutional network with an attention mechanism, transforms input graphs into a latent feature space. This process is semi-supervised, meaning in addition to the input networks, the model is also trained using GO labels as a proxy for functional roles of SNPs. The model’s objective function is composed of two parts. The first is a classification loss based on the model’s ability to predict labels from the latent feature embeddings. The other part is reconstruction loss, calculated from the squared differences between the reconstructed and input graphs. The reconstructed network is created by computing the complete inner product for all pairs of SNP embedding vectors.

In summary, BIONIC has two objectives:

1) Minimizing reconstruction loss to discover optimal node embeddings (unsupervised loss)

2) Minimizing classification loss to predict the class labels of nodes using their embeddings (semi-supervised loss).

The total loss is calculated by taking a weighted average of these two loss functions, and the loss weights are defined by the user.

#### Semi-supervised learning to generate integrated embeddings

The BIONIC architecture is composed of sequential graph attention (GAT) layers, which are graph convolutional network layers with multiple attention heads. The final learned embedding for each SNP is the result of summing the outputs of all GAT layers, which allows features from different neighborhood sizes to contribute to the final representation. These final embeddings (*F*) are used to generate a reconstructed network (*Â*):

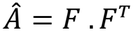

Where *F* is an *n x d* matrix of node features, *n* is the number of nodes, and *d* is the user-defined dimension of the feature space. The unsupervised reconstruction loss is then computed as the average difference between the reconstructed and the real input networks by:

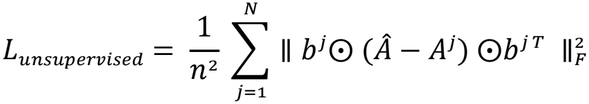

Here, *b^j^* is the mask that excludes pairs of nodes not present in the *j* − *t*ℎ input network.

The semi-supervised classification loss is the average cross-entropy of the predicted labels for the training nodes. The labels are predicted by multiplying embeddings with a learnable transform matrix, then applying a sigmoid function to them. The classification loss for each batch is computed by:

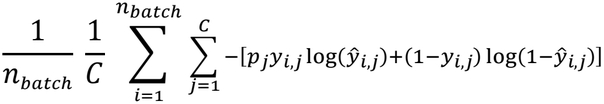

Where *n_batc_*_ℎ_ is the number of nodes (SNPs) in the batch, *C* is total number of classes (GO terms), *y_i_*_,*j*_ is the true label, *ŷ_i_*_,*j*_ is the predicted label, and *p_j_* is the positive sample weight for class *j*. For a given class *j*, the positive sample weight *p_j_* is introduced to counteract class imbalance. Let 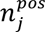 be the total number of nodes (SNPs) with a positive label, 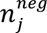 be the total number of nodes (SNPs) with a negative label for that same class:

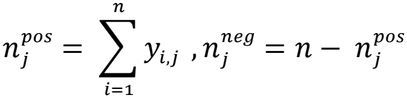

To address potential training instability from random batch sampling, the maximum standard deviation of the sampling distribution for the number of positive samples in a batch (*batc*ℎ_*max* _*dev*) is calculated using the Finite Population Correction (FPC):

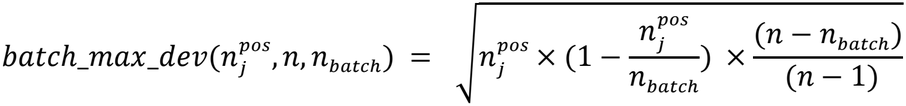

This value is then used to calculate 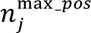, which extrapolates the per-batch variance to the full dataset, creating a stabilized count of positive samples:

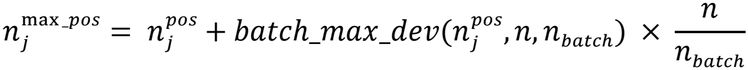

Next, the initial positive sample weight, 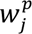, is calculated as the ratio of negative samples to this stabilized count of positive samples:

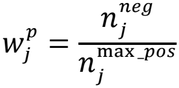

To prevent very small classes from having an excessive influence on training, this initial weight is then rescaled by a user-defined factor (*scale*) to produce a raw weight:

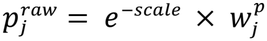

Finally, to ensure stability, the final weight *p_j_* is set to 1 if the raw weight is less than 1 or if the class is very small (< 10 SNPs):

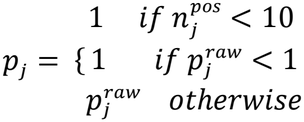

For this process, we implemented a five-fold, gene-based train-test split. The model was trained with the following hyperparameters: we employed two GAT layers, each with ten attention heads, a hidden dimension of 64, and a final node feature dimension of 96. The node neighborhood subsampling size was 6. The training was performed with a learning rate of 0.0001, a batch size of 1000, for 200 epochs. The total loss was a weighted average, with the weight for the unsupervised loss set to 0.8 and the weight for the classification loss set to 0.2. Any additional hyper-parameters not specified here were set to their default BIONIC values.

#### Adaptations to the BIONIC Framework

For this study, several key modifications were made to the standard BIONIC framework to address specific analytical goals and practical challenges for this specific problem. First, to prevent large Gene Ontology (GO) classes from dominating the training process, the classification loss function was modified to include the class-specific weights (*p_j_*) detailed above. These weights increased the effect of positive samples in smaller GO classes, ensuring the model gives more importance to these functionally specific terms during training. Second, to manage GPU memory limitations, only the top 1% of edges from the profile similarity network were used as input to BIONIC. This adaptation enhanced performance without a major loss of information, as this top percentile contained the vast majority of non-random functional signals. Finally, we customized the downstream prediction pipeline by training separate logistic regression models for each GO term using the BIONIC-generated embeddings. This customization of the classification module for BIONIC was chosen to reduce the risk of overfitting and make the learned classification models more interpretable.

#### Predicting GO functions with trained classifiers

Once BIONIC had generated the final, function-informed node embeddings, we used them to predict GO term membership. We trained a separate logistic regression classifier for each GO term on the embeddings from the training set, which were then used to predict the likelihood of each unlabeled (masked) SNP of being a member of that GO term. This method decreases the risk of overfitting while also being less platform dependent and more accessible. In summary, the prediction of GO labels for SNPs was formally defined as:

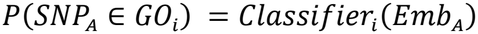

Here, *Emb_A_* represents the embeddings (latent features) of a specific SNP (*SNP_A_*) learned by BIONIC from the input networks and provided SNP-GO labels. The function, *Classifier_i_*(), is the logistic regression model trained on the available annotation labels for a specific GO class, *GO_i_*.

To generate the training and test sets for this process, we employed five train-test splits of the SNP-GO annotation labels based on genes. In each split, the labels of SNPs mapped to one-fifth of the genes were masked from the model. This gene-based approach prevented data leakage that could occur if the model learns from SNPs in close genomic proximity to the test SNPs. To ensure the test sets are of similar size despite the disparity in the number of SNPs mapped to each gene, we divided genes into 20 bins based on their SNP count and then created five subsets from each bin for masking. Because SNPs can be mapped to multiple genes, it was possible for a single SNP to be in the test set across multiple splits.

#### Evaluation of function predictions

The predictions made on the masked SNPs from the five test sets were evaluated in two ways: assessing the accuracy of predictions for each individual SNP, and assessing the overall performance for each GO term. BIONIC uses random sampling for splitting nodes (SNPs) into different batches during each training epoch. Also, the latent embeddings are initialized randomly. These, in addition to other factors such as dropout, make BIONIC a non-deterministic model, similar to the majority of neural network models. To account for this stochasticity we ran each training set five times and evaluated each test set multiple times (a total of 25 = 5 runs x 5 different sets of masked labels, for each set of input networks).

First, to evaluate the predictions for individual SNPs within each run, our analysis focused on the top 100 predicted GO terms for each masked SNP, which simulated a real-world annotation scenario. We assessed performance by finding the rank of the first true positive prediction amongst the strongest GO term prediction scores for each SNP. This process began by calculating the average predicted likelihood *P̂* for a given SNP (*SNP_A_*) belonging to a GO term (*GO_i_*), across all test splits (*r*) where it was masked.

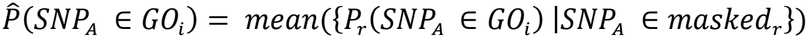

where *P_r_*(*SNP_A_* ∈ *GO_i_*) is the predicted probability (likelihood) of *SNP_A_* being in the *GO_i_* in the train-test split *r*. Next, for that SNP, the average probabilities were collected and sorted in descending order, and the ranks of its true GO terms were kept to create a list of ranks for the correct predictions (*GO*_*Ranks_A_*):

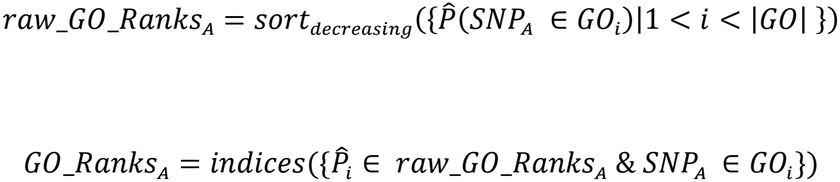

where |*GO*| is the total number of GO classes in the standard. The final performance metric, (*TP*_*rank*), was the best (minimum) rank from this list:

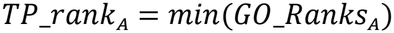

The cumulative distribution of these ranks (*TP*_*rank*) from the five runs were then averaged and the resulting distribution was plotted to show the proportion of SNPs with at least one true prediction at or below a given rank threshold. To assess the significance of the true performance curve, it was compared against an empirical random baseline generated via permutation analysis. For each SNP, one hundred random permutations of GO annotations were performed, and the rank of the first annotated GO term (first positive label) in the SNP’s shuffled annotation vector was utilized to construct a cumulative distribution comparable to the real predictions. The permutations were performed on SNPs pseudo-independently, which means that SNPs were randomly divided into groups of 500 SNPs each, and the GO annotation labels were randomized within each group of SNPs. This approach was used because performing permutations on each SNP profile independently is computationally intensive, whereas combining SNPs randomly produced equivalent results while substantially reducing computation time.

Second, the performance for each individual GO term within each BIONIC test run was assessed using the previously introduced normalized AUPRC and AUPRCFold metrics, and the aggregate performance for each GO term was summarized by evaluating average-normalized AUPRC and AUPRCFold scores across multiple runs. We generated two p-values for each GO term to quantify the significance of these measures. The first p-value was generated by applying a one-sided, one-sample Student’s t-test to the normalized AUPRC values of each GO term from all test runs, testing whether their mean was greater than zero (null hypothesis: mean = 0), and the p-values were adjusted for multiple testing using the Holm-Bonferroni method [147]. An empirical p-value was also generated to measure the significance of the metrics based on permutation analysis.

Because executing the BIONIC pipeline on numerous random networks is computationally expensive, our empirical p-value calculation used an alternative approach to create a null distribution. We generated 100 (*N_Perm_*) random prediction vectors for each GO term from a uniform distribution with a range of 0 to 1. These vectors were utilized as predicted probabilities in each permutation. The permutation p-value for each GO term was then calculated as the proportion of random permutations in which the resulting AUPRC (*AUPRC*_*g*_^(*i*)^) was greater than or equal to the real AUPRC observed for that term:

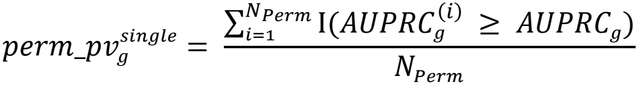

#### Constructing functional networks from BIONIC embeddings and evaluating a SNP co-annotation network

After evaluating the predictions for individual SNPs and GO terms, the final step was to construct a new pairwise functional network from the BIONIC node embeddings. This network was designed to represent the functional similarity between SNP pairs and was evaluated for overall functional coherence using the FLEX pipeline. The classic approach for constructing similarity networks from node embeddings is to use a geometric metric, such as Cosine or Euclidean distance, in the feature space. However, this approach is agnostic to the trained GO term classifiers. A GO classifier might only use a few dimensions of the embeddings to predict class labels, which means a geometric metric that considers all dimensions may produce low predicted similarity despite the functional information included in embeddings. To overcome this limitation, we used a method that directly leveraged the trained GO classifiers. Specifically, we computed the co-annotation joint probability of a pair of SNPs, taking the maximum projected joint probability as the functional similarity:

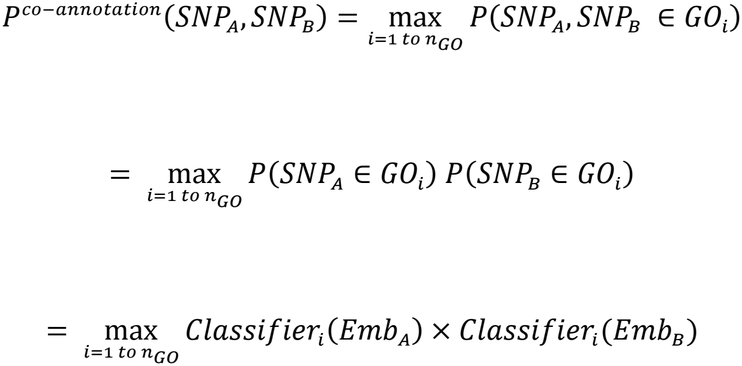

in which *Classifier_i_*() is the trained logistic regression classifier for the *i* − *t*ℎ GO term *GO_i_*, and *Emb_A_* and *Emb_B_* are the learned node embeddings for SNPs *A* and *B*. Because the train-test split was completed at the gene level, there were pairs of SNPs that appeared in test sets in several runs. The pairwise score for each pair was then calculated by averaging the predicted co-annotation probability over runs that included both SNPs in the test set.

The final SNP co-annotation probability network was evaluated for functional enrichment using the FLEX pipeline, similar to the evaluation of the original functional networks. To prevent data leakage and ensure an unbiased evaluation, a modification was made to the procedure: only SNP pairs in which both SNPs were masked together in at least one of the test runs were evaluated.

## Abbreviations

ADHD: attention-deficit/hyperactivity disorder
ASD: autism spectrum disorder
AUPRC: area under the precision-recall curve
BIONIC: Biological Network Integration using Convolutions
BridGE: Bridging Gene sets with Epistasis
CIDR: Center for Inherited Disease Research
dbGaP: database of Genotypes and Phenotypes
FLEX: Functional evaluation of experimental perturbations
GAT: graph attention network
GO: Gene Ontology
GWAS: genome-wide association study
IPDGC: International Parkinson’s Disease Genomics Consortium
LD: linkage disequilibrium
MAF: minor allele frequency
MDS: multidimensional scaling
NGRC: NeuroGenetics Research Consortium
NINDS: National Institute of Neurological Disorders and Stroke
PD: Parkinson’s disease
PR: precision-recall
SNP: single-nucleotide polymorphism

## Declarations

### Ethics approval and consent to participate

This study is a secondary analysis of de-identified human genotype and phenotype data obtained from dbGaP (phs000918, phs000089, phs000196, phs000126) under approved access.

### Consent for publication

Not applicable.

### Availability of data and materials

The datasets analyzed in this study are available from dbGaP under controlled access:

- IPDGC NeuroX, phs000918.v1.p1, https://www.ncbi.nlm.nih.gov/projects/gap/cgi-bin/study.cgi?study_id=phs000918.v1.p1 [41]
- NINDS, phs000089.v3.p2, https://www.ncbi.nlm.nih.gov/projects/gap/cgi-bin/study.cgi?study_id=phs000089.v3.p2 [42]
- NGRC, phs000196.v2.p1, https://www.ncbi.nlm.nih.gov/projects/gap/cgi-bin/study.cgi?study_id=phs000196.v2.p1 [43]
- CIDR, phs000126.v1.p1, https://www.ncbi.nlm.nih.gov/projects/gap/cgi-bin/study.cgi?study_id=phs000126.v1.p1 [44]

Results generated in this study are included in the article and its additional files. Source code is available at https://github.com/csbio/GWAS2Func.

### Author contributions

MH, WW and CLM conceived the study and designed the method. MH developed the software, performed the analyses and prepared the figures. WW contributed to methodology, data processing, quality control, and interpretation. CLM supervised the study and acquired funding. MH drafted the manuscript, and WW and CLM revised it. All authors read and approved the final manuscript.

### Use of Large Language Models

During the preparation of this manuscript, the authors used Claude Sonnet 5.5 to refine the language and readability of the text. The authors thoroughly reviewed and edited the manuscript and take full responsibility for the accuracy, integrity, and originality of this work.

## Acknowledgements

We thank Mathew Fischbach for testing and reviewing the code and for helpful comments. The data used in this study were obtained from the NIH database of Genotypes and Phenotypes (dbGaP; https://www.ncbi.nlm.nih.gov/gap). We thank the submitting investigators and the participants of each study. The International Parkinson’s Disease Genomics Consortium (IPDGC) NeuroX Dataset was obtained through dbGaP accession number phs000918.v1.p1. We acknowledge the IPDGC, the National Institute of Neurological Disorders and Stroke (NINDS), the National Institute on Aging (NIA), and DoD USAMRAA proposal 10064005/11348001. Funding support for the NINDS-Genome-Wide Genotyping in Parkinson’s Disease study was provided by NINDS and the Intramural Research Program of the NIA, and the genotyping of samples was provided by NINDS. The dataset used for the analyses described in this manuscript was obtained from the NINDS Database found at https://www.ncbi.nlm.nih.gov/gap through dbGaP accession number phs000089.v3.p2. The NeuroGenetics Research Consortium (NGRC) Parkinson’s Disease Study (submitting investigator: Dr. Haydeh Payami) was obtained through dbGaP accession number phs000196.v2.p1. It was supported by NINDS award R01NS36960, with genotyping provided by the Center for Inherited Disease Research (CIDR) under NIH contract HHSN268200782096C. The CIDR Genome Wide Association Study in Familial Parkinson Disease (submitting investigators: Dr. Tatiana Foroud and Dr. Richard H. Myers) was obtained through dbGaP accession number phs000126.v1.p1. It was supported by NINDS grants R01NS037167 (PROGENI) and R01NS036711 (GenePD), with genotyping provided by CIDR under NIH contract HHSN268200782096C. We thank Minnesota Supercomputing Institute (MSI) at the University of Minnesota for providing essential computational resources that contributed to the research results reported in this paper.

## Supplementary results

**Additional file 1 - .pdf:** This file contains all the supplementary figures.

**Additional file 2 - .xlsx:** This table contains the evaluation results for all GO terms based on the functional network derived from the IPDGC cohort.

**Additional file 3 - .xlsx:** The features of the subgraph (sub-network) formed by the top 500 similarity links (SNP pairs with highest similarity scores) of the functional network generated from the IPDGC cohort. Features include structural information (clustering), vertex and edge attributes, associated SNPs and genes, and pathway enrichment analysis results. Cluster IDs 1 and 2 correspond to the blue and red clusters, respectively, in Fig. 4B-C.

**Additional file 4 - .xlsx:** The top 20 predicted SNPs to be annotated for each GO term with adjusted t-test p-value < 0.05 (equivalent to significant normalized AUPRCs across the majority of the runs), based on the predicted probabilities by the GAT model trained on the functional network of the IPDGC cohort, provided with full SNP GO annotations (without masking).

**Additional file 5 - .xlsx:** GO term class-level evaluation of SNP label prediction using latent representations obtained by applying BIONIC to the functional network of the IPDGC cohort; The file contains three sheets: 1) “Average”: contains one row per GO term, summarizing the evaluation results of the prediction power for it (Student’s t-test used to aggregate performances from multiple runs into an adjusted p-value). 2) “Best”: Contains one row per GO term, corresponding to the run (i.e., one of 25 test runs) that achieved the highest normalized AUPRC for that term. 3) “All”: Contains evaluation results for all test-splits per GO term across all BIONIC runs. The evaluation results for some GO terms have been excluded due to the limited number of SNPs annotated for them in the training set.

**Additional file 6 - .xlsx:** The top 20 predicted SNPs for each GO term with adjusted t-test p-value < 0.05 (equivalent to significant normalized AUPRCs across the majority of the runs), based on the predicted probabilities by the GAT model trained on the functional networks of the three PD cohorts with small sample sizes (NGRC, NINDS, CIDR), provided with full SNP GO annotations (without masking).

**Additional file 7 - .xlsx:** GO term class-level evaluation of SNP label prediction using latent representations obtained by applying BIONIC to the functional networks of the three PD cohorts with small sample sizes (NGRC, NINDS, CIDR). The file has the same format as Additional file 5.

**Additional file 8 - .xlsx:** The features of the subgraph (sub-network) formed by the high-confidence predicted links (SNP pairs with consistently high predicted probability of co-annotation across five BIONIC runs) of the integrated functional networks obtained by applying BIONIC to the functional networks of the three PD cohorts with small sample sizes (NGRC, NINDS, CIDR). Features include structural information (clustering), vertex and edge attributes, associated SNPs and genes, and pathway enrichment analysis results.

