## Additional file 1 for "Discovering functional networks from GWAS-derived genetic interactions"

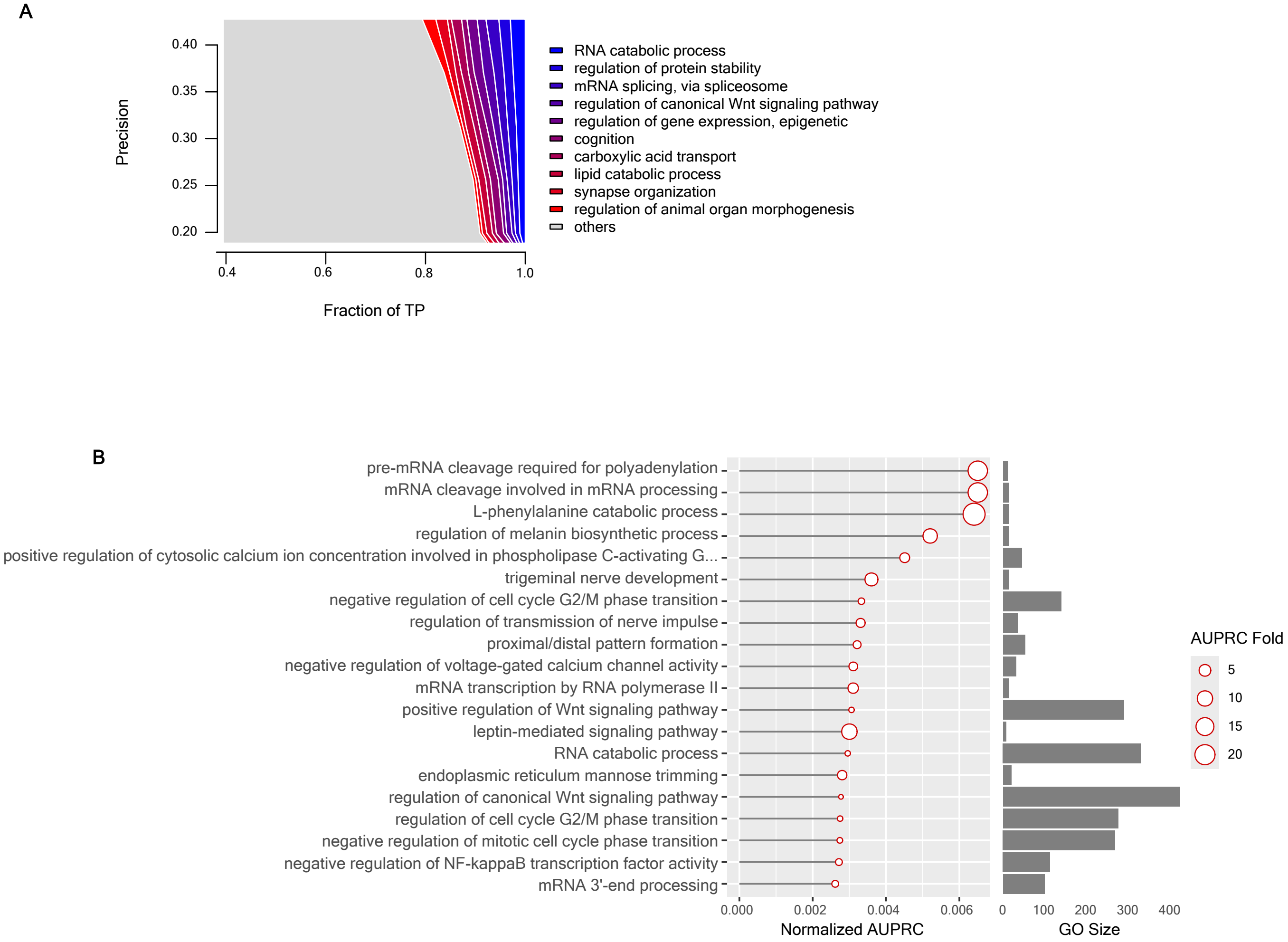


Figure S1. Class-level evaluation of GO terms in one predicted BIONIC-processed functional network from the IPDGC cohort. **A)** Contribution of GO terms to functional enrichment. A contribution plot shows the relative fraction of true positive SNP pairs at each precision level that are co-annotated by individual GO terms. GO terms with the largest contributions at high precision levels are highlighted. **B)** Top enriched GO terms by normalized AUPRC (pairwise). Segment plot highlights the top 20 GO terms ranked by normalized AUPRC. Circle size indicates AUPRC fold-enrichment relative to random (AUPRCFold), and bar length reflects GO term size.

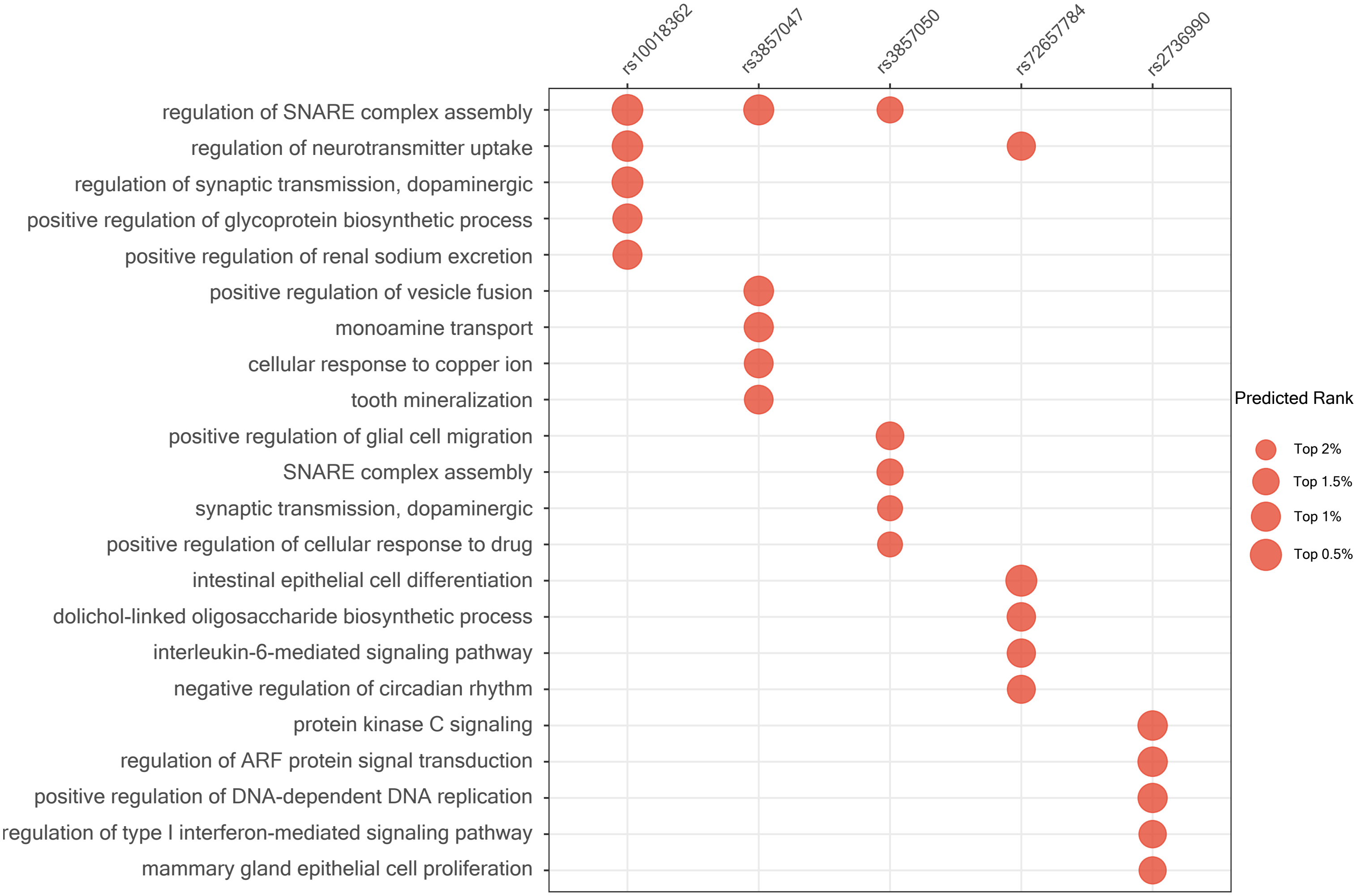


Figure S2. Predicted functional annotations for SNCA-linked SNPs highlight overlapping dopaminergic functions while suggesting SNP-specific roles. Dot plot summarizes the top five predicted Gene Ontology (GO) biological process terms for each of five SNPs linked to the SNCA gene. For each SNP, the predicted GO terms across five different BIONIC runs (with same input data and parameters) were aggregated. This was done by computing average rank of the predicted probability for each GO term among all SNPs. The five GO terms with the lowest average rank were selected for each SNP, if they were among the SNP's top 100 predicted GO terms in a minimum of 4 BIONIC runs. Each column corresponds to a SNP, and each row to a predicted GO term. Dot size reflects the rank percentile (larger dots indicate higher ranks). Many of the top-ranked terms converge on synaptic vesicle trafficking and dopaminergic signaling (e.g., synaptic transmission, dopaminergic, monoamine transport), consistent with α-synuclein's established role in presynaptic function. In contrast, SNP-specific predictions implicate glial activation and inflammatory signaling (glial cell migration, IL-6 signaling pathway) or non-motor processes such as circadian rhythm regulation.

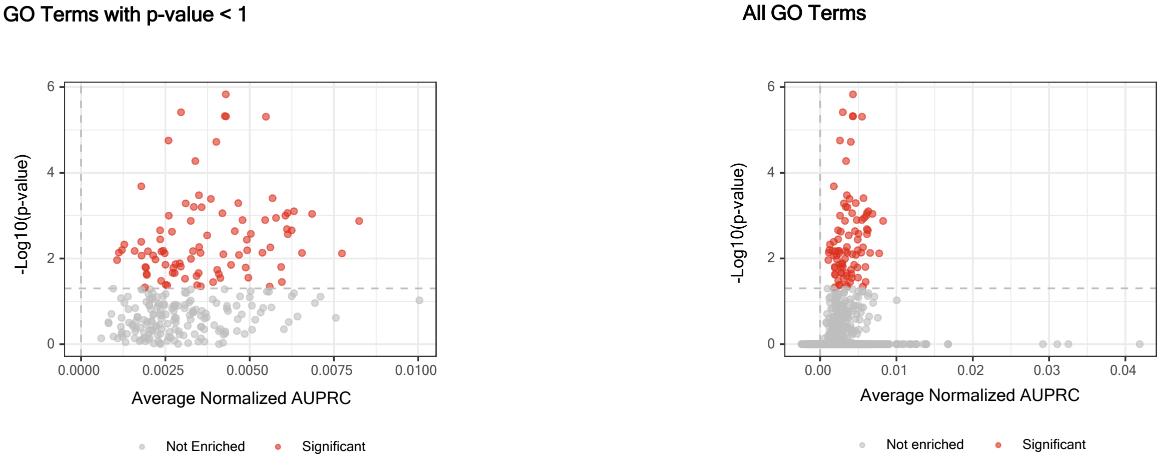


Figure S3. Significance of GO-term performances across repeated BIONIC runs and cross-validation splits of the IPDGC cohort. Each point represents one Gene Ontology (GO) term evaluated for class-level prediction from SNP embeddings generated by running the BIONIC five independent times and i n each run, we performed five train-test splits of GO labels (25 measurements per GO term total). For each train-test split, we computed a normalized AUPRC for that GO term (see Methods). For every GO term we 1) aggregated its 25 normalized AUPRC values, 2) tested whether the mean normalized AUPRC is greater than zero using a one-sided t-test, and 3) adjusted p-values across terms by the Holm–Bonferroni procedure (Methods). Points are plotted by mean normalized AUPRC on x-axis and $\log_{10}$(adjusted p-value) on y-axis. Points are colored by significance (adjusted $p < 0.05$ = “Significant”, $\geq 0.05$ = “Not enriched”); a horizontal reference line at $-\log_{10}(0.05)$ indicates the significance cutoff. **Left panel:** Zoomed view showing only GO terms with adjusted $p < 1$ (i.e., excluding terms with adjusted p exactly equal to 1) to facilitate inspection of near-significant and significant classes. **Right panel:** Full view including all tested GO terms, showing the complete distribution of mean performance versus significance.

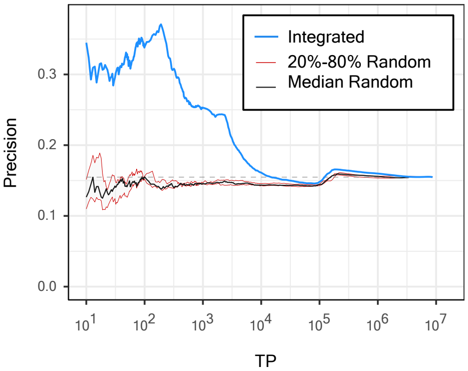


Figure S4. Evaluation of BIONIC integration for randomized networks. To assess whether the integration model overfits to noise, we generated 15 randomized similarity networks by applying five different phenotype label permutations across three PD cohorts. These randomized networks were then used as input to BIONIC, and the resulting random integrated networks were evaluated for functional enrichment. The precision-recall (PR) curve of a real integrated network is shown (blue), alongside the median (black) and 20th-80th percentile range (red) of precision values from the 5 integrated networks from randomized input networks. Precision was computed using pairwise GO co-annotation of SNPs. The integrated networks built from randomized inputs do not show signals exceeding the null range, confirming that BIONIC requires meaningful information in the input networks to achieve functional enrichment.

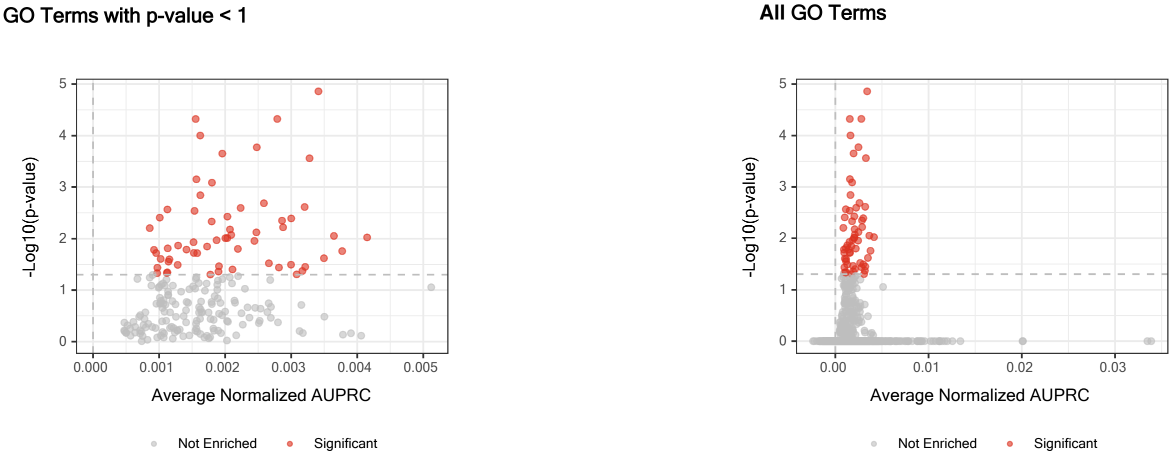


Figure S5. Significance of GO-term performances across repeated BIONIC runs and cross-validation splits for the three PD cohorts (NGRC, NINDS, CIDR). Each point represents one Gene Ontology (GO) term evaluated for class-level prediction from SNP embeddings generated by running the BIONIC five independent times and i n each run, we performed five train-test splits of GO labels (25 measurements per GO term total). For each train-test split, we computed a normalized AUPRC for that GO term (see Methods). For every GO term we 1) aggregated its 25 normalized AUPRC values, 2) tested whether the mean normalized AUPRC is greater than zero using a one-sided t-test, and 3) adjusted p-values across terms by the Holm–Bonferroni procedure
(Methods). Points are plotted by mean normalized AUPRC on x-axis and $\log_{10}$(adjusted p-value) on y-axis. Points are colored by significance (adjusted $p < 0.05$ = “Significant”, $\geq 0.05$ = “Not enriched”); a horizontal reference line at $-\log_{10}(0.05)$ indicates the significance cutoff. **Left panel:** Zoomed view showing only GO terms with adjusted $p < 1$ (i.e., excluding terms with adjusted p exactly equal to 1) to facilitate inspection of near-significant and significant classes. **Right panel:** Full view including all tested GO terms, showing the complete distribution of mean performance versus significance.

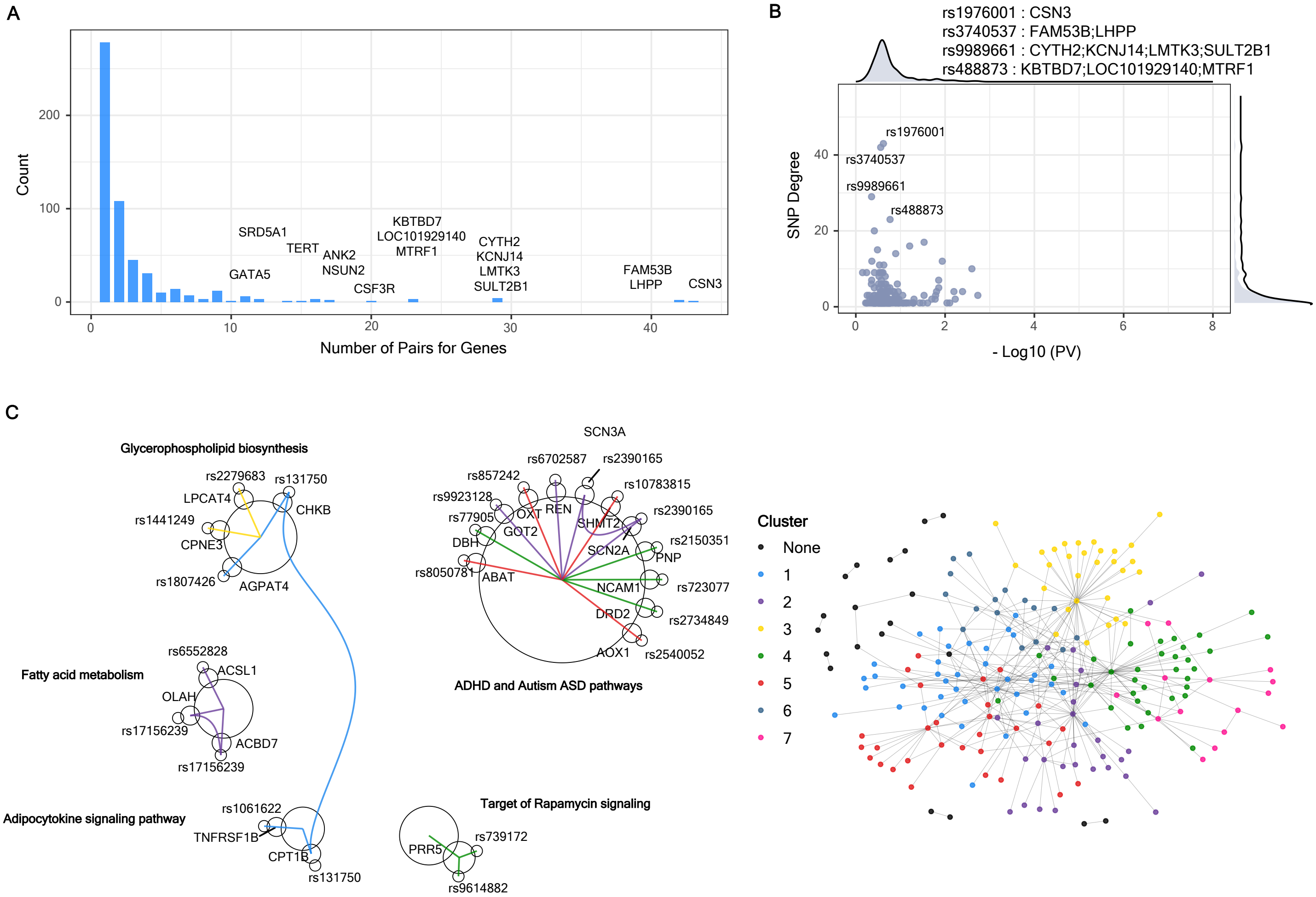


Figure S6. High-confidence SNP pairs in the integrated networks reflect Parkinson's disease-relevant biology. **A)** Gene contributions to the top predicted pairs. Histogram shows the distribution of gene degrees, defined as the number of the high-confidence SNP pairs involving SNPs mapped to each gene. Genes with the highest contributions are labeled; ANK2, FAM53B, and LHPP are the notable contributors. **B)** Marginal effects versus network centrality. Scatter plot compares p-values in $-\log_{10}$ scale from SNP-level marginal association tests (x-axis) with node degrees in the high-confidence subnetwork (y-axis). No overall correlation is observed (Pearson's correlation coefficient $= -0.01$), and unlike the functional network of the IPDGC cohort (Fig. 4A), there are no SNPs with strong marginal effect and high node degree. **C)** Network structure and pathway enrichments of the high-confidence subnetwork. **Right:** Graph visualization of the high-confidence SNP pairs from the integrated networks, where edges represent predicted functional links and nodes represent SNPs, colored by their assigned community (clusters). Only clusters with a minimum of 5 SNPs are valid and other clusters are not considered (tagged “None”). **Left:** Circular cactus-tree layout showing pathway enrichments within clusters. Large circles represent enriched pathways; medium circles indicate genes annotated to those pathways; small circles represent SNPs mapped to those genes. Edges denote hierarchical or overlap relationships: pathway-gene, gene-SNP, and pathway-pathway (via shared genes). SNPs involved in multiple pathways are shown only once, within the larger enriched pathway. Cluster identity is indicated by the color of edges.
